# Human B-cell leukemia arises from a targetable preleukemic stem cell reservoir

**DOI:** 10.64898/2026.12.04.771481

**Authors:** Miguel Quijada-Álamo, Nikita Poddar, Grace Freed, Saul Carcamo, Persephone Fiore, Ke Wang, Mimi Zhang, Lois Kelly, Clifford Chao, Natalia Ramirez-Sotelo, Jiamin Chen, Isabella G. Martinez, Subrina Autar, Shayan Saniei, Zinedine Hoque, Joann Arandela, Cristina Megino-Luque, Joseph Tripodi, Vesna Najfeld, Ilaria Iacobucci, Qingsong Gao, Hannah Levavi, Zhihong Chen, Franco Izzo, Sarah K. Tasian, Charles Mullighan, Bridget K. Marcellino, Dan Hasson, Elvin Wagenblast

## Abstract

Many leukemias arise from preleukemic cells that carry the founder mutation but are not malignant, persisting silently for years. In myeloid malignancy they are well characterized and therapeutically targetable. In B-cell acute lymphoblastic leukemia (B-ALL), they survive therapy and seed relapse, yet their dependencies are unknown. We induced the endogenous Philadelphia chromosome translocation by CRISPR/Cas9 in human primary hematopoietic stem and progenitor cells, followed by xenotransplantation. This generated a preleukemic state arising in hematopoietic stem cells that expanded inflammatory ProB cells without leukemic self-renewal, requiring a cooperating lesion to transform. Preleukemic hematopoietic stem cells depended on oxidative phosphorylation, shared by Philadelphia-like and other high-risk B-ALL. Inhibiting oxidative phosphorylation depleted this human preleukemic reservoir in xenografts and in hematopoietic stem cells from B-ALL patients.

## INTRODUCTION

Relapse remains a major cause of treatment failure in acute lymphoblastic leukemia (ALL), even in kinase-driven subtypes where targeted therapy has transformed outcomes (*1*). It increasingly appears to arise not from the dominant clone at diagnosis but from an ancestral subclone that preceded it (*2*). In myeloid malignancy such clones are well characterized as clonal hematopoiesis, in which a somatic mutation confers a fitness advantage on a hematopoietic stem cell (HSC) years before, or independent of, transformation, and whose metabolic and inflammatory dependencies show promise as druggable dependencies (*3*, *4*). No equivalent characterization exists for lymphoid malignancy (*5*), and what sustains the preleukemic state there is unknown.

Indirect evidence argues that B-cell ALL (B-ALL) also begins as a silent preleukemic founder clone. Monozygotic twins with concordant B-ALL share an identical initiating fusion but acquire distinct secondary lesions, placing the founder event before birth (*6*, *7*). ALL-associated fusion transcripts can be traced back to to neonatal blood spots obtained years before diagnosis and are detectable in individuals who never develop leukemia (*8–12*). Candidate preleukemic cells carrying ETV6::RUNX1 have been inferred from patient material (*13*), but unlike their myeloid counterpart they have never been generated experimentally in human cells, and their biology remains undefined. Such clones are difficult to capture from a healthy donor, let alone from the fetal or neonatal windows in which these fusions first arise.

In Philadelphia chromosome-positive (Ph^+^) B-ALL, driven by the *BCR::ABL1* fusion, such a preleukemic reservoir is directly measurable in patients. In 22.5% of children with Ph^+^ ALL, the fusion persists well above the level of leukemia-specific measurable residual disease (MRD) and is carried by non-leukemic cells of several lineages, placing its origin in the HSC compartment (*14*, *15*). This multilineage reservoir is not eliminated by tyrosine kinase inhibitor (TKI) therapy. *BCR::ABL1*-positive stem cells have been implicated in lineage switch after CD19-directed immunotherapy (*16*) and in relapse arising years later from a genetically distinct clone carrying the same fusion (*2*, *17*, *18*). Single-cell profiling shows that lineage-plastic, high-risk B-ALL subtypes are enriched for multipotent hematopoietic stem and progenitor cell (HSPC)-like transcriptional states that independently predict inferior outcome (*19*), consistent with transformation from a more primitive cell of origin. Whether they can be targeted before relapse is unknown.

Here, we describe a model that recapitulates the preleukemic stage of human B-ALL and its progression to overt leukemia, by inducing the endogenous *BCR::ABL1* translocation with CRISPR/Cas9 in human primary HSPCs across four stages of hematopoietic development, followed by xenotransplantation. Using this tool, we define the cellular origin, developmental context, and inflammatory and metabolic dependencies of the preleukemic state, and provide proof of concept for targeting it before transformation.

## RESULTS

### Endogenous *BCR::ABL1* induction generates a lymphoid preleukemic state in human HSPCs

To model *BCR::ABL1* leukemogenesis under physiological conditions, we used CRISPR/Cas9 to induce the endogenous t(9;22) translocation in human primary CD34^+^ HSPCs. Paired guide RNAs targeting the native *BCR* and *ABL1* breakpoints generated the reciprocal translocation at the endogenous loci, placing the p190 and p210 fusions under the native *BCR* promoter rather than under lentiviral overexpression, and Sanger sequencing across the junction confirmed both (Fig. S1A). In culture, the fraction of *BCR::ABL1*-positive cells increased progressively over three weeks among colony-forming progenitors and in bulk (Fig. S1, B and C), consistent with a clonal growth advantage conferred by both fusion isoforms.

We next applied this approach to CD34^+^ HSPCs from four stages of human hematopoietic development, fetal liver (FL, n = 4 donors), umbilical cord blood (CB, n = 2), pediatric bone marrow (P-BM, n = 2), and adult bone marrow (A-BM, n = 3), and xenotransplanted into NSG recipients (Fig. 1A). Both isoforms engrafted robustly in all four contexts, yielding 170 genotype-verified xenografts (Fig. 1B). Lymphoid (CD19^+^) and myeloid (CD33^+^) output were unaltered by either isoform in FL, CB, and P-BM. In A-BM the two isoforms drove opposing lineage biases, p190 favoring lymphoid and p210 myeloid output (Fig. 1B and Fig. S1D), the latter resembling chronic myeloid leukemia (CML), which clinically arises in adults carrying p210 (*20*). A-BM p210 grafts showed granulocytic (CD66b^+^) and monocytic (CD14^+^) expansion, a CD26^+^CD34^+^ population characteristic of CML leukemic stem cells(*21*), and CML-like histology (Fig. 1, C and D). FISH on sorted populations confirmed that the majority of cells were *BCR::ABL1*-positive in vivo (Fig. S1F).

**Figure 1.**
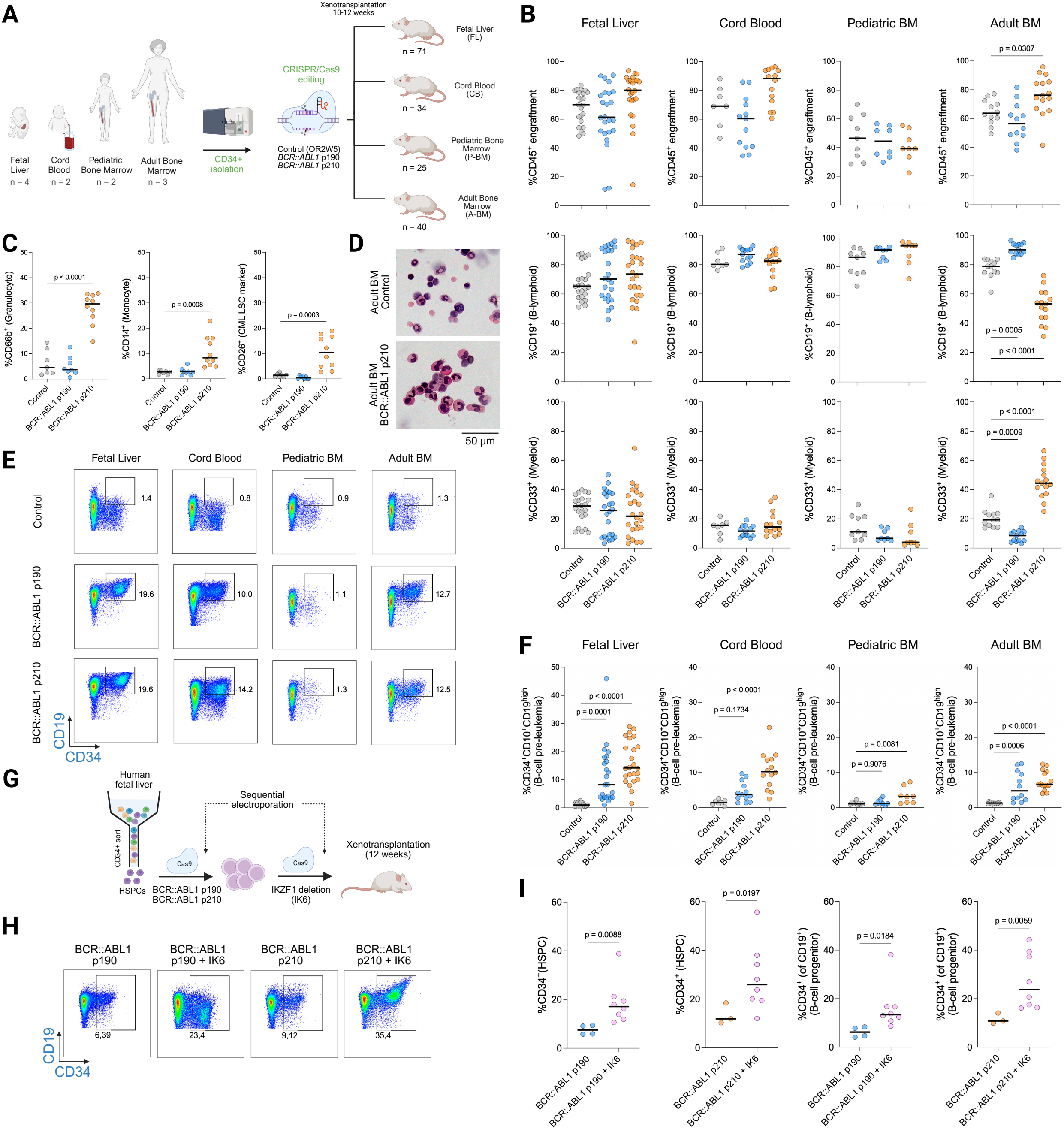
Characterization of *BCR::ABL1*^+^ human hematopoiesis across developmental states. **(A)** Experimental overview. CD34^+^ HSPCs isolated from human fetal liver (FL; n = 4 donors), cord blood (CB; n = 2), pediatric bone marrow (P-BM; n = 2), and adult bone marrow (A-BM; n = 3) were edited by CRISPR/Cas9 to induce the endogenous *BCR::ABL1* p190 or p210 fusion, or with control gRNAs targeting *OR2W5*, and xenotransplanted into NSG mice for 10-12 weeks. Total numbers of genotype-verified xenografts: FL, n = 71; CB, n = 34; P-BM, n = 25; A-BM, n = 40. **(B)** Human CD45^+^ engraftment (top row), CD19^+^ B-lymphoid output (middle row) and CD33^+^ myeloid output (bottom row) in the injected femur of xenografts from each developmental context (CD45^+^ engraftment out of total live cells; CD19^+^ and CD33^+^ as a percentage of human CD45^+^ cells). **(C)** Frequency of CD66b^+^ granulocytes, CD14^+^ monocytes and CD26^+^ cells within CD34+ cells (CML leukemic stem cell marker) in A-BM xenografts (CD66b^+^ and CD14^+^ as a percentage of human CD45+ cells; CD26+ out of CD45^+^CD34^+^ HSPCs). **(D)** Representative H&E-stained cytospin preparations of human cells isolated from A-BM control, *BCR::ABL1* p190 and *BCR::ABL1* p210 xenografts. **(E)** Representative flow cytometry plots of CD19 and CD34 B-cell progenitor expression in total human CD19^+^ B cells from control, *BCR::ABL1* p190 and *BCR::ABL1* p210 xenografts in each developmental context. Gates indicate the CD34^+^CD10^+^CD19^high^ preleukemic population and numbers indicate its frequency. **(F)** Frequency of CD34^+^CD10^+^CD19^high^ cells (B-cell preleukemia, out of total CD19^+^ B cells) in xenografts from each developmental context. **(G)** Experimental overview of sequential CRISPR-mediated induction of *BCR::ABL1* isoforms and IK6 deletion. FL CD34^+^ HSPCs (n = 2 donors) were electroporated first with control, BCR::ABL1 p190 or BCR::ABL1 p210 gRNAs and then with gRNAs inducing the IKZF1 exon 4-7 deletion (IK6), followed by xenotransplantation into NSG mice for 12 weeks. **(H)** Representative flow cytometry plots of CD19 and CD34 expression in human total CD19^+^ B cells from *BCR::ABL1* p190, BCR::ABL1 p190 + IK6, BCR::ABL1 p210 and BCR::ABL1 p210 + IK6 xenografts. Gates indicate the CD34^+^ B-cell progenitor fraction. **(I)** Frequency of total CD34^+^ cells within the human CD45^+^ cells (left two panels) and of CD34^+^ cells within the total CD19^+^ B cell fraction (right two panels) in xenografts from the groups in (H). Each dot represents one mouse; horizontal lines indicate mean (panels B, C, F and I). P values were calculated by one-way ANOVA with Tukey’s multiple-comparisons test within each developmental context (panels B, C and F) or unpaired Student’s t test (panel I); only significant comparisons are shown.

Within the lymphoid progenitor compartment, both isoforms expanded an immunophenotypically distinct CD34^+^CD10^+^CD19^high^ population in early and late developmental stages that was absent from control-edited xenografts (Fig. 1, E and F). To determine whether this population was preleukemic or already leukemic, we performed secondary limiting-dilution transplantation and found no increase in leukemia-initiating cell frequency for either isoform (Fig. S2A), Unlike B-ALL blasts, these cells therefore lack the self-renewal that defines leukemic transformation (*22–24*). Sequential introduction of the *IKZF1* exon 4-7 deletion (IK6) (*25*) into *BCR::ABL1*-edited FL HSPCs expanded a CD34^+^CD19^+^ B-cell progenitor population beyond either isoform alone in a subset of xenografts (Fig. 1, H and I; Fig. S2B), while others developed a CD34^+^CD33^+^ myeloid progenitor expansion compatible with acute myeloid leukemia (AML), more frequent with p210 (*26*) (Fig. S2C). *BCR::ABL1* + IK6 cells also gave higher engraftment and a greater CD34^+^ fraction in secondary transplantation (Fig. S2D). A cooperating lesion is therefore required for leukemic transformation of the *BCR::ABL1* preleukemic state.

*BCR::ABL1* and other B-ALL fusions have been proposed to arise in the HSC (*2*, *15*), so we immunophenotypically characterized the HSPC compartment across all four developmental contexts. Both isoforms depleted CD34^+^CD38^-^CD45RA^-^CD90^+^ HSCs, including long-term and short-term HSCs, and expanded CD34^+^CD38^-^CD45RA^+^ multi-lymphoid progenitors (MLPs) (Fig. S3, A to F). To identify the cell of origin, we FACS-purified HSCs, MLPs, and common lymphoid progenitors (CLPs) from FL, introduced each isoform separately into each population, and transplanted at limiting dilution. Only HSC-derived grafts produced the preleukemic phenotype, for either isoform, whereas MLP- and CLP-derived did not (Fig. S3, G and H), supporting the HSC as the cell of origin.

### A transcriptionally and epigenetically distinct ProB preleukemic state

To resolve the programs underlying this preleukemic state, we performed single-cell RNA sequencing (scRNA-seq) on genotype-verified xenografts from all four developmental contexts, with paired single-cell ATAC sequencing (scATAC-seq) in FL and A-BM (Fig. 2A and Fig. S4A). UMAP visualization resolved a transcriptionally distinct ProB population (ProB VDJ 2) present in *BCR::ABL1*-edited but absent in control-edited xenografts, corresponding to the CD34^+^CD10^+^CD19^high^ population defined immunophenotypically (Fig. 2, B and C). We additionally captured an HSC/LMPP/EarlyGMP cluster, enabling interrogation of the stem cell compartment. Cluster identity was validated using canonical lineage markers (Fig. S4B) and by restriction of the fetal-specific genes *IGF2BP3* and *LIN28B* to FL and CB (Fig. S4C) (*27*, *28*). ProB VDJ 2 was significantly enriched by both isoforms across developmental contexts (Fig. S4D), whereas myeloid and progenitor bias was restricted to A-BM p210, mirroring the CML-like phenotype in this context. HSC depletion occurred with both isoforms in every context except A-BM p210. Paired scATAC-seq recovered the same cell types, the same population-level changes and confirmed cluster identity by chromVAR motif accessibility (Fig. S5, A to D).

**Figure 2.**
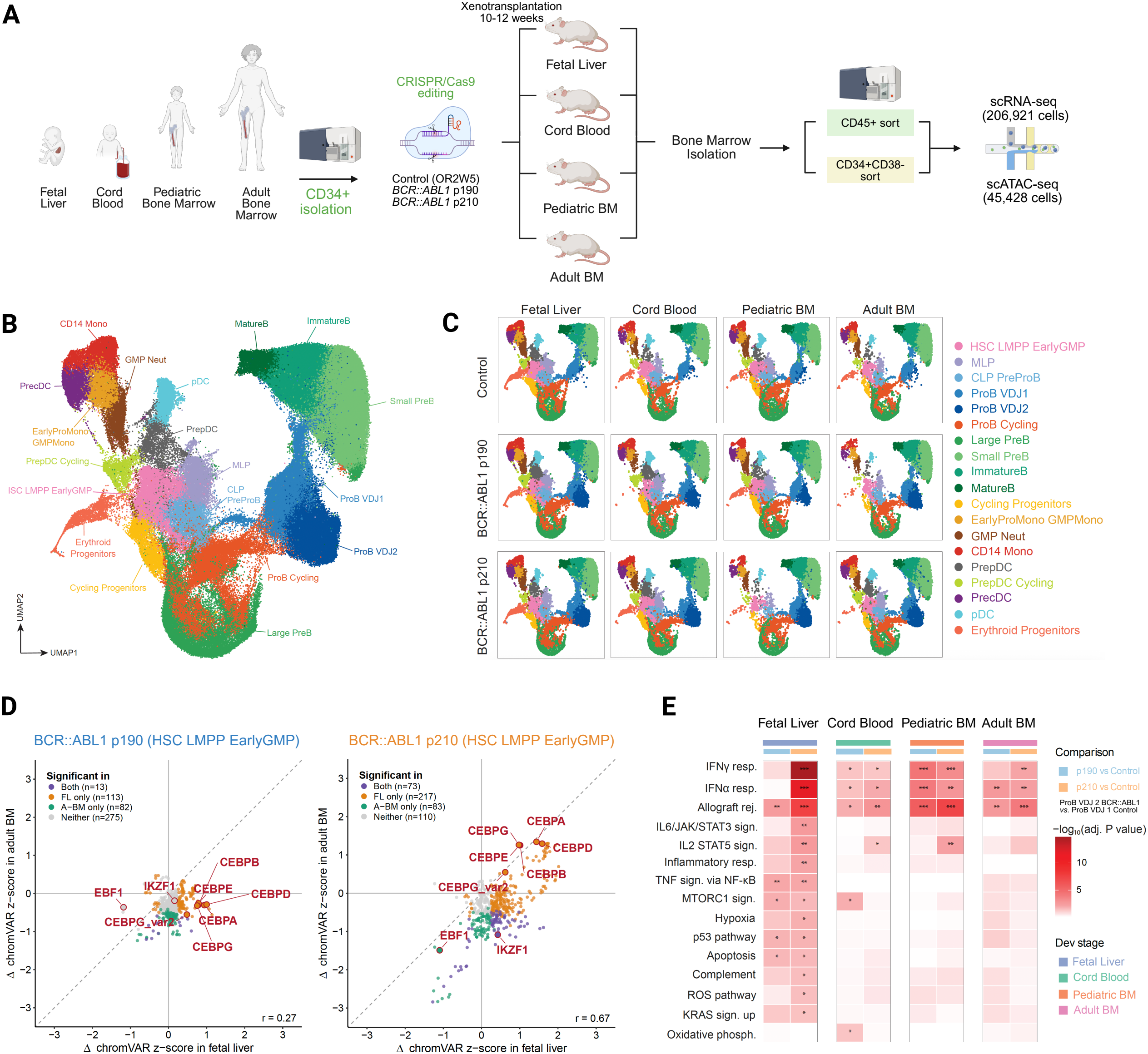
Single-cell characterization of human *BCR::ABL1*^+^ preleukemia. **(A)** Experimental overview. CD34^+^ HSPCs from FL, CB, P-BM and A-BM were edited with control (OR2W5), *BCR::ABL1* p190 or *BCR::ABL1* p210 and xenotransplanted into NSG mice for 10-12 weeks. Bone marrow from 2-3 mice per condition was pooled, and following mouse cell depletion, human CD45^+^ cells were sorted from the bone marrow and enriched for the primitive CD34^+^CD38^−^ fraction for single-cell RNA sequencing (scRNA-seq; 206,921 cells in total) across all four developmental contexts (FL, n = 2 independent xenograft experiments; CB, P-BM, and A-BM, n = 1 each) and for single-cell ATAC sequencing (scATAC-seq; 45,428 cells in total) in FL and A-BM. **(B)** UMAP of the combined scRNA-seq dataset, resolving 19 clusters annotated using canonical lineage markers (Fig. S4). **(C)** UMAPs from (B) split by developmental context (columns) and genotype (rows). **(D)** Comparison of chromVAR transcription factor (TF) motif accessibility changes induced by BCR::ABL1 p190 (left) and p210 (right) relative to developmental stage-matched control in the HSC/LMPP/Early GMP cluster of FL (x axis) and A-BM (y axis) xenografts. Each dot represents a TF motif and is colored by the context(s) in which the change was significant (both, FL only, A-BM only, or neither). CEBP family motifs (CEBPA, CEBPB, CEBPD, CEBPE, CEBPG) and the lymphoid TF motifs IKZF1 and EBF1 are highlighted. The dashed line indicates identical changes in both contexts, and r indicates the Pearson correlation coefficient. Full motif lists are provided in Table S1 and S2. **(E)** Hallmark pathway enrichment in the ProB VDJ 2 cluster relative to the ProB VDJ 1 cluster for p190 and p210 xenografts compared with control, for each developmental context. Color indicates −log10(adjusted P value); * adjusted P < 0.05, ** < 0.01, *** < 0.001. Pathway enrichment was calculated by over-representation analysis (ORA) of significantly upregulated genes.

To understand why CML transformation by p210 is restricted to an adult context, we compared chromVAR motif accessibility against stage-matched controls in the HSC/LMPP/EarlyGMP cluster of FL and A-BM xenografts (Fig. 2D, Table S1 and S2). In FL, 113 motifs changed with p190 and 217 motifs with p210, almost all gaining accessibility, whereas changes in A-BM were almost entirely losses, so motifs opened in FL were unchanged or closed in adult cells. Myeloid CEBP family motifs gained accessibility in FL under both isoforms, and in A-BM HSCs neither isoform changed them significantly, although p190 trended toward closure while p210 retained the positive shift. The lymphoid motifs IKZF1 and EBF1 lost accessibility in A-BM p210. These differences resolved in committed progenitors, where CEBP accessibility increased in A-BM GMPs under p210 but not p190, and lymphoid motif accessibility fell in A-BM MLPs under p210 (Fig. S5, E and F). The same fusion therefore remodels HSC chromatin differently across development, and only p210 in the adult combines retained CEBP accessibility with loss of lymphoid motif accessibility, a myeloid-biased chromatin state that becomes significant in committed progenitors.

Differential expression analysis across all populations identified ProB VDJ 2 as the most transcriptionally distinct population in every developmental context (Fig. S6A). As expected, ProB VDJ 2 showed strong STAT5 activation relative to control ProB cells (ProB VDJ 1), the canonical output of BCR::ABL1 kinase activity (*29*), together with marked upregulation of IFN-γ and TNF-α response programs, most pronounced in FL for both isoforms (Fig. 2E). Most dysregulated genes were shared between p190 and p210 (Fig. S6B), and 84 genes were commonly dysregulated in all eight isoform-context comparisons (Fig. S6C and Table S3), indicating that the preleukemic ProB program converges between isoforms and across development. The magnitude of the response was consistently greater for p210, which also activated STAT5 more strongly, in line with prior reports (*30*). TNF-α upregulation extended to other lymphoid progenitors (ProB cycling, CLP Pre ProB), whereas myeloid progenitors (GMP, Early ProMono) were enriched for IFN responses without TNF-α activation (Fig. S6D).

ProB VDJ 2 cells were predominantly in G1 phase (Fig. S7A) and occupied a terminal, differentiation-arrested position by pseudotime (Fig. S7B), while expressing high levels of the V(D)J recombination machinery *RAG1*, *RAG2* and *DNTT* relative to other populations (Fig. S7, C and D). B cell receptor sequencing showed no shared rearrangements among ProB VDJ 2 cells (Fig. S7, E to G). This population is therefore polyclonal rather than the progeny of a single transformed ProB cell, and is continuously generated from the HSPC compartment, further supporting an HSC origin. Together, BCR::ABL1 drives polyclonal expansion and differentiation arrest of a ProB population that retains recombinase expression, creating a permissive substrate for a cooperating lesion and progression to overt leukemia.

### BCR::ABL1 preleukemia remodels the HSC compartment through inflammatory signaling

To infer the gene regulatory networks underlying this state, we applied SCENIC+ to the paired scRNA-seq and scATAC-seq data, which showed concordant transcriptional and chromatin accessibility changes across clusters (Fig. S8A). MEF2C, ZNF423, and REL were among the regulons most specific to ProB VDJ 2 (Fig. 3A and Fig. S8B), and their target genes were selectively upregulated relative to normal ProB cells. Each regulon mapped to a distinct arm of the inflammatory program, with MEF2C targets enriched for interferon signaling, ZNF423 targets for IL2-STAT5 signaling and REL targets for TNF-α signaling (Fig. 3B and Fig. S8C), nominating them as candidate drivers of this program in preleukemic ProB cells. TNF-α and IFN-γ responses were upregulated in ProB VDJ 2 across developmental contexts (Fig. 3C and Fig. S8, D and F).

**Figure 3.**
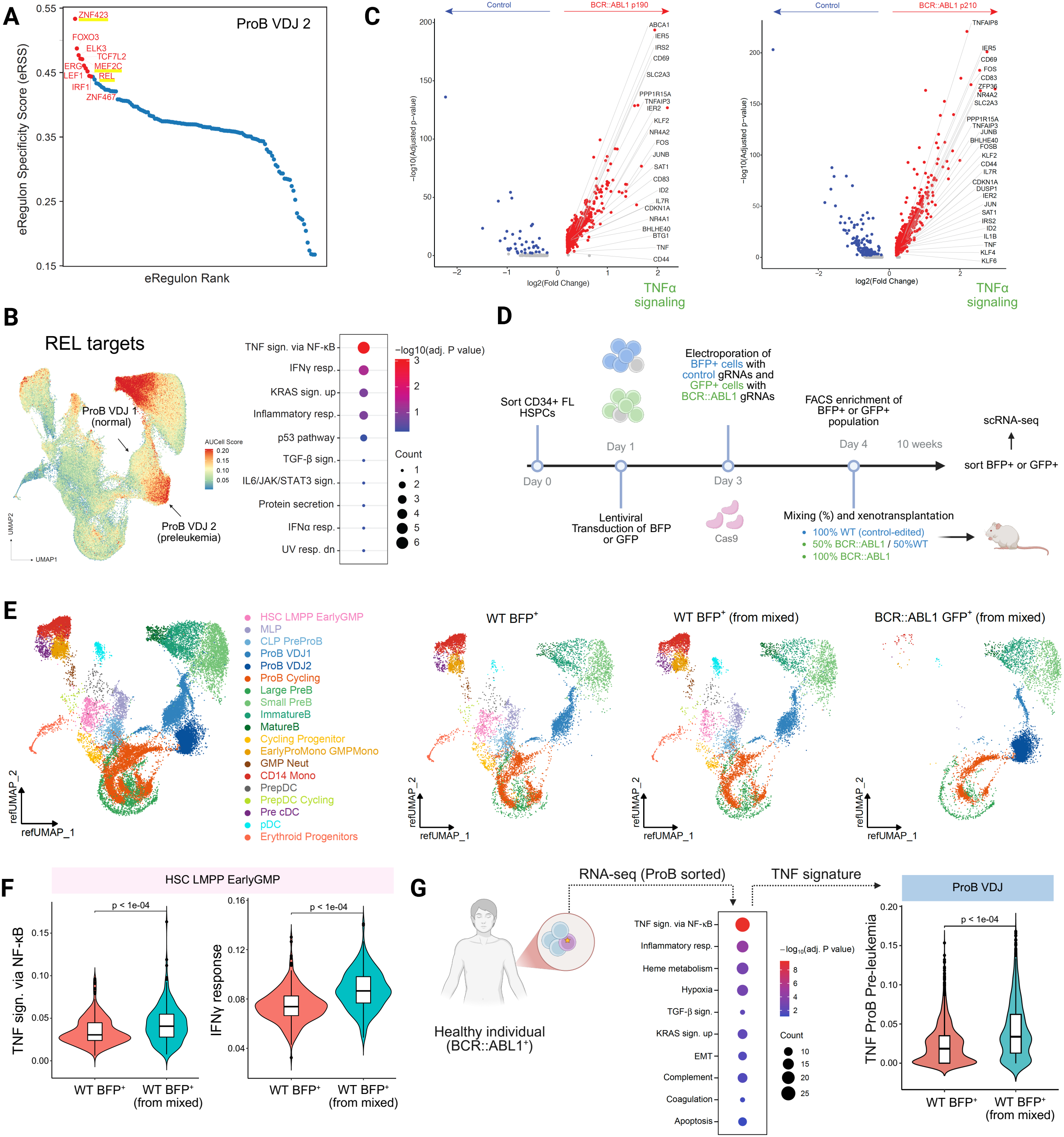
A TNF-enriched inflammatory program in *BCR::ABL1*^+^ preleukemia shapes the HSC compartment. **(A)** Regulon specificity scores (eRSS) of SCENIC+ regulons in ProB VDJ 2 (preleukemic) versus ProB VDJ 1 (normal) cells, using the combined FL and A-BM scRNA-seq and scATAC-seq datasets. Regulons are ranked by eRSS and candidate regulons are highlighted in yellow. **(B)** UMAP showing the AUCell enrichment score of REL regulon target genes and Hallmark pathways (ORA) enriched among the target genes of each regulon (dot size indicates gene count, color indicates −log10 adjusted P value). **(C)** Volcano plots of differentially expressed genes in ProB VDJ 2 cells from FL *BCR::ABL1* p190 (left) and p210 (right) xenografts relative to control ProB VDJ 1 cells. Genes upregulated in the preleukemic population are shown in red and downregulated genes in blue; TNF-α signaling genes are labeled. (Wilcoxon rank–sum test; adjusted p < 0.01, |log2 fold change| > 0.2) **(D)** Experimental overview of the in vivo mixing experiment. FL CD34^+^ HSPCs were sorted (day 0) and transduced with BFP or GFP lentivirus (day 1). BFP^+^ cells were electroporated with control gRNAs and GFP^+^ cells with *BCR::ABL1* p190 gRNAs (day 3). BFP^+^ and GFP^+^ populations were subsequently FACS-enriched (day 4). Cells were mixed at the indicated ratios (100% WT control-edited, 50% *BCR::ABL1*/50% WT or 100% *BCR::ABL1*) and xenotransplanted into NSG mice. After 10 weeks, BFP^+^ and GFP^+^ human cells were sorted for scRNA-seq. **(E)** UMAP of the scRNA-seq dataset from the mixing experiment, projected onto the reference UMAP of the main scRNA-seq dataset (Fig. 2B), colored by cell type (left) and split by sample: WT BFP^+^ cells from the 100% WT group (n = 9444 cells), WT BFP^+^ cells from the mixed group (n = 9113 cells) and *BCR::ABL1* GFP^+^ cells from the mixed group (n = 9383 cells) (right). **(F)** TNF-α signaling via NF-κB (left) and IFN-γ response (right) module scores in the HSC/LMPP/Early GMP cluster of WT BFP^+^ cells from the 100% WT group versus WT BFP^+^ cells from the mixed group. Box plots show the median and interquartile range. P values were calculated by two-sided Mann-Whitney U test. **(G)** Left, schematic of the reanalysis of bulk RNA-seq data from sorted ProB cells of a healthy individual carrying a BCR::ABL1 fusion (*12*), compared with the three fusion-negative donors. Middle, Hallmark pathways enriched among genes upregulated in the *BCR::ABL1*^+^ individual’s ProB cells (dot size indicates gene count, color indicates −log10(adjusted P value)). Right, TNF module score (derived from the *BCR::ABL1*^+^ individual ProB signature) in ProB VDJ cells of WT BFP^+^ cells from the 100% WT group versus the mixed group. P values were calculated by two-sided Mann-Whitney U test.

To identify the source of this signaling, we measured TNF-α in the supernatants of CD19^+^ and CD33^+^ cells sorted from primary FL xenografts. Both CD19^+^ lymphoid and CD33^+^ myeloid cells from p190- and p210-edited xenografts released more TNF-α than controls (Fig. S8E). Because inflammatory cytokines regulate HSC quiescence and function (*31*, *32*), we asked how HSCs respond to this environment. Within the HSC LMPP EarlyGMP cluster, *BCR::ABL1*-edited cells upregulated IFN-γ response, as in ProB VDJ 2 cells (Fig. S8F), consistent with STAT5-driven induction of interferon-responsive genes (*33*). TNF-α signaling, by contrast, was elevated in ProB VDJ 2 and other B-cell progenitors but downregulated in these HSCs (Fig. S8F), suggesting that the founder-altered HSC adapts to an inflammatory environment it helps create, as reported for clonal hematopoiesis (*34*, *35*).

To assess whether wild-type HSCs respond to a preleukemic niche, we labeled FL CD34^+^ HSPCs with BFP or GFP, edited BFP^+^ cells with control gRNAs and GFP^+^ cells with p190 gRNAs, and transplanted three cohorts, all BFP^+^, a 1:1 mixture, and all GFP^+^ (Fig. 3D). After 10 weeks we sorted each population separately for scRNA-seq and projected the cells onto the main UMAP. GFP^+^ cells alone generated ProB VDJ 2, confirming the genotype specificity of this population and GFP^+^ hematopoiesis was lymphoid-biased while retaining myeloid output (Fig. 3E). Wild-type BFP^+^ HSCs from the mixed cohort showed increased TNF-α and IFN-γ signaling relative to those from the all-BFP^+^ cohort (Fig. 3F), and wild-type lymphoid progenitors from the mixed cohort upregulated TNF-α with reduced oxidative phosphorylation in HSCs and lymphoid progenitors (Fig. S8G).

We next asked whether this occurs in humans. In a healthy donor carrying *BCR::ABL1* (*12*), bulk RNA-seq of sorted ProB cells showed TNF-α/NF-κB targets as the most enriched pathway relative to three other healthy donors (Fig. 3G). A TNF signature derived from this profile was higher in wild-type BFP^+^ ProB cells from the mixed cohort than in those from the all-BFP^+^ cohort (Fig. 3G), placing this individual’s ProB cells in the same inflammatory state as the bystander cells in our model. Preleukemic cells therefore induce inflammatory responses in neighboring wild-type HSCs and progenitors.

### OXPHOS dependency is a targetable vulnerability of preleukemic HSCs

To identify vulnerabilities of the preleukemic HSC, we returned to the single-cell data and found oxidative phosphorylation (OXPHOS) and MYC targets among the most upregulated programs in *BCR::ABL1*-edited HSCs from early developmental contexts relative to controls (Fig. 4, A and B, and Fig. S9, A and B). Seahorse extracellular flux analysis showed increased ATP-linked respiration in edited HSPCs (Fig. 4C), with increased mitochondrial mass by MitoTracker staining (Fig. S9C). To ask whether this program is present in patients with Ph^+^ B-ALL, we derived an OXPHOS score from the preleukemic HSCs in our model (Table S4) and leveraged a single-cell RNA-seq dataset of Ph^+^ B-ALL (*19*). Relative to healthy individuals, Ph^+^ patients showed elevated OXPHOS scores in the HSC/LMPP/GMP and early lymphoid compartments but not in ProB cells (Fig. 4D and Fig. S9D), locating the program in the primitive compartment rather than in the leukemic progeny.

**Figure 4.**
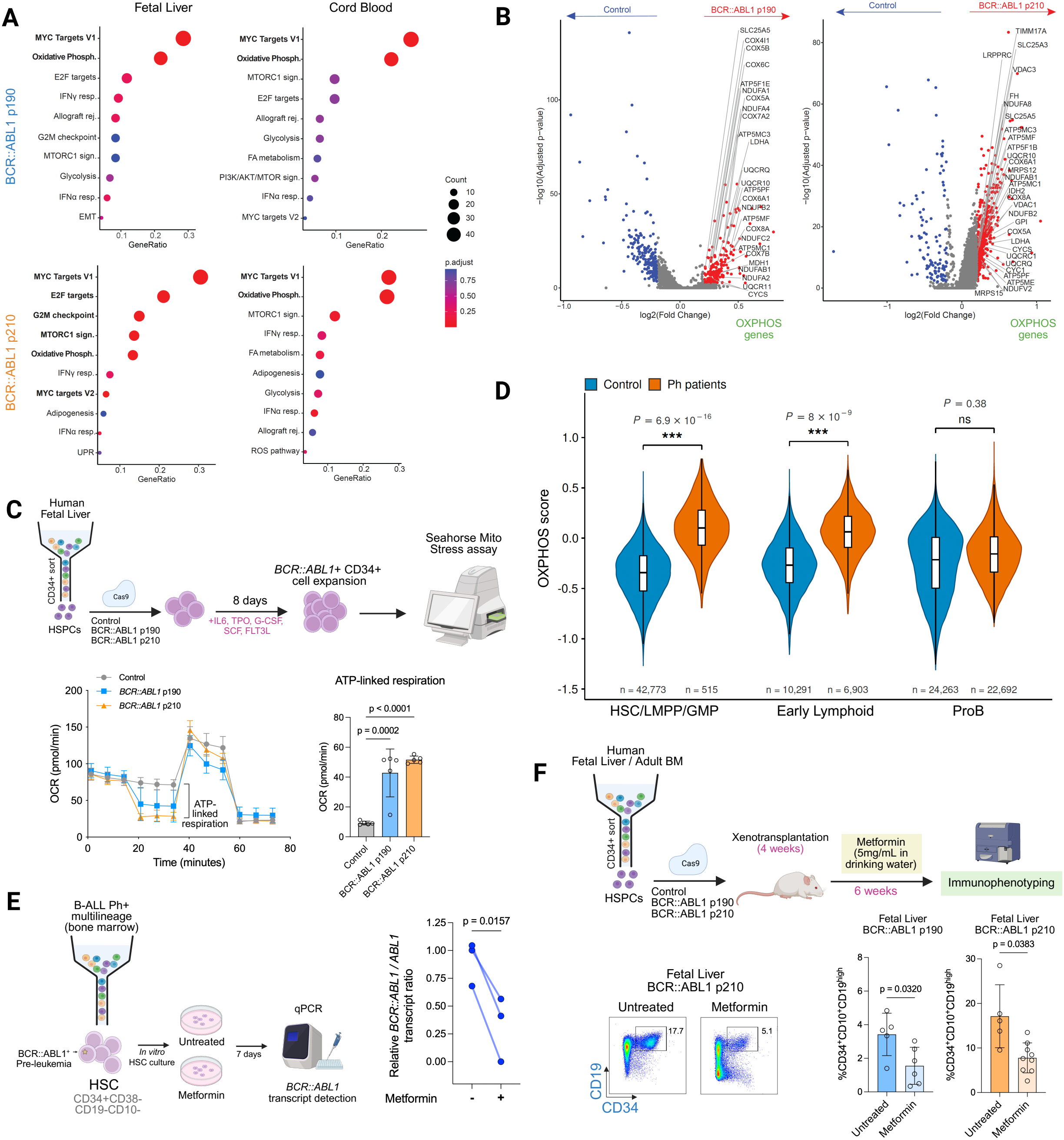
OXPHOS dependency of *BCR::ABL1*^+^ preleukemic HSCs. **(A)** Hallmark pathways significantly upregulated in the HSC LMPP Early GMP cluster of *BCR::ABL1* p190 (top) and p210 (bottom) xenografts compared with control, in FL (left) and CB (right). Dot size indicates the number of genes, color indicates adjusted P value, and the x axis indicates the gene ratio. Pathways were identified by ORA analysis. **(B)** Volcano plots of differentially expressed genes in the HSC LMPP Early GMP cluster of FL *BCR::ABL1* p190 (left) and p210 (right) xenografts compared with control. Top upregulated genes of the Hallmark OXPHOS gene set are labelled. **(C)** Seahorse Mito Stress assay of FL CD34^+^ HSPCs edited with control, *BCR::ABL1* p190 or *BCR::ABL1* p210 gRNAs and expanded for 8 days in vitro. Top, experimental overview. Bottom left, oxygen consumption rate (OCR) over time following sequential addition of oligomycin, FCCP and rotenone/antimycin A. Bottom right, quantification of ATP-linked respiration. Data are mean ± s.d. of 5 technical replicates. P values were calculated by one-way ANOVA with multiple-comparisons test. **(D)** OXPHOS module score in HSC/LMPP/GMP, early lymphoid and ProB populations from single-cell RNA-seq data of patients with Ph^+^ B-ALL (n = 6 patients) and healthy control reference samples (*19*). Cell numbers are indicated in the plot. P values were calculated using a linear mixed-effects model (score ∼ group + (1 | sample)), followed by Benjamini–Hochberg correction for multiple testing across the three states; ns, not significant. **(E)** Left, experimental overview. HSCs (CD34^+^CD38^−^CD19^−^CD10^−^) were sorted from bone marrow mononuclear cells of patients with multilineage Ph^+^ B-ALL and cultured in vitro with vehicle or 500 μM metformin for 7 days. Right, *BCR::ABL1*/*ABL1* transcript ratio measured by qPCR, relative to vehicle-treated cells (n = 3 patients; lines connect paired samples from the same patient). P value was calculated by paired t test. **(F)** Top, experimental overview. FL or A-BM CD34^+^ HSPCs were edited with control, *BCR::ABL1* p190 or *BCR::ABL1* p210 gRNAs and xenotransplanted into NSG mice. Four weeks after transplantation, mice received metformin (5 mg/mL in drinking water) or untreated water for 6 weeks. Bottom left, representative flow cytometry plots of CD19 and CD34 expression in human CD45^+^ cells from FL *BCR::ABL1* p210 xenografts; the gate indicates the CD34^+^CD10^+^CD19^high^ preleukemic population and numbers indicate its frequency. Bottom right, frequency of CD34^+^CD10^+^CD19^high^ cells in FL *BCR::ABL1* p190 and p210 xenografts. Each dot represents one mouse; bars indicate mean ± s.d. P values were calculated by unpaired t test. Results for control-edited and A-BM BCR::ABL1 p210 xenografts are shown in Fig. S9.

To test whether these cells depend on OXPHOS, we used metformin, an FDA-approved antidiabetic drug that inhibits mitochondrial complex I (*36*, *37*). *BCR::ABL1* p190- and p210-edited FL CD34^+^ HSPCs were mixed with control-edited cells and cultured with metformin, which reduced *BCR::ABL1* transcript levels relative to vehicle (Fig. S9E). We then sorted the primitive CD34^+^CD38^-^CD19^-^CD10^-^ HSC compartment from three multilineage Ph^+^ B-ALL patients with persistent molecular MRD positivity, confirmed the fusion transcript was present, and found that metformin reduced the transcript in every sample (Fig. 4E). The more selective complex I inhibitor IACS-010759 produced a comparable reduction in two of these samples (Fig. S9F).

FL and A-BM CD34^+^ HSPCs edited with *BCR::ABL1* p190 or p210 were transplanted into NSG recipients, which received metformin in drinking water from four weeks after transplantation (Fig. 4F). Metformin reduced the CD34^+^CD10^+^CD19^high^ ProB population for both isoforms (Fig. 4F), and in p190 xenografts partially corrected the lymphoid bias, with increased myeloid and erythroid output (Fig. S9G). Neither shift occurred in control-edited grafts, where metformin did not alter engraftment of lineage output. In A-BM p210 grafts, however, metformin reduced the preleukemic ProB population without affecting the CML-like myeloid expansion in the same animals (Fig. S9H). OXPHOS inhibition therefore depleted the preleukemic clone without detectable effect on normal human hematopoiesis, and the dependency is lost once transformation has occurred.

### An OXPHOS-dependent preleukemic HSC state is conserved across Ph-like and multipotent B-ALL

Multilineage involvement of the initiating lesion, a hallmark of the *BCR::ABL1* preleukemic reservoir, has also been reported in Philadelphia-like (Ph-like) B-ALL (*38*), suggesting it is not unique to *BCR::ABL1*. We therefore built an endogenous model of *IL7R*-mutant Ph-like B-ALL, knocking the recurrent 12-base-pair insertion in *IL7R* exon 6 (*39*) into human primary FL CD34^+^ HSPCs and xenotransplanting the edited cells (Fig. 5A). *IL7R*-mutant xenografts engrafted robustly with CD19^+^ lymphoid output comparable to control but expanded the CD34^+^CD10^+^CD19^high^ preleukemic ProB population as in BCR::ABL1 xenografts (Fig. 5, B and C), with reduced mature CD20^+^ B cells and reduced CD34^+^CD33^+^ myeloid progenitor, consistent with lymphoid differentiation arrest (Fig. S10A). ScRNA-seq identified the same ProB VDJ 2 preleukemic population, expanded specifically in *IL7R*-mutant cells (Fig. 5D and Fig. S10, B to H), with upregulated TNF-α and IFN-γ responses relative to control ProB cells and an elevated OXPHOS score in the HSC cluster (Fig. 5E and Fig. S10I). As in the BCR::ABL1 model, TNF-α signaling was restricted to lymphoid progenitors while the IFN-γ response extended to myeloid progenitors (Fig. S10I). This convergence defines a shared preleukemic state across Ph^+^ and Ph-like B-ALL.

**Figure 5.**
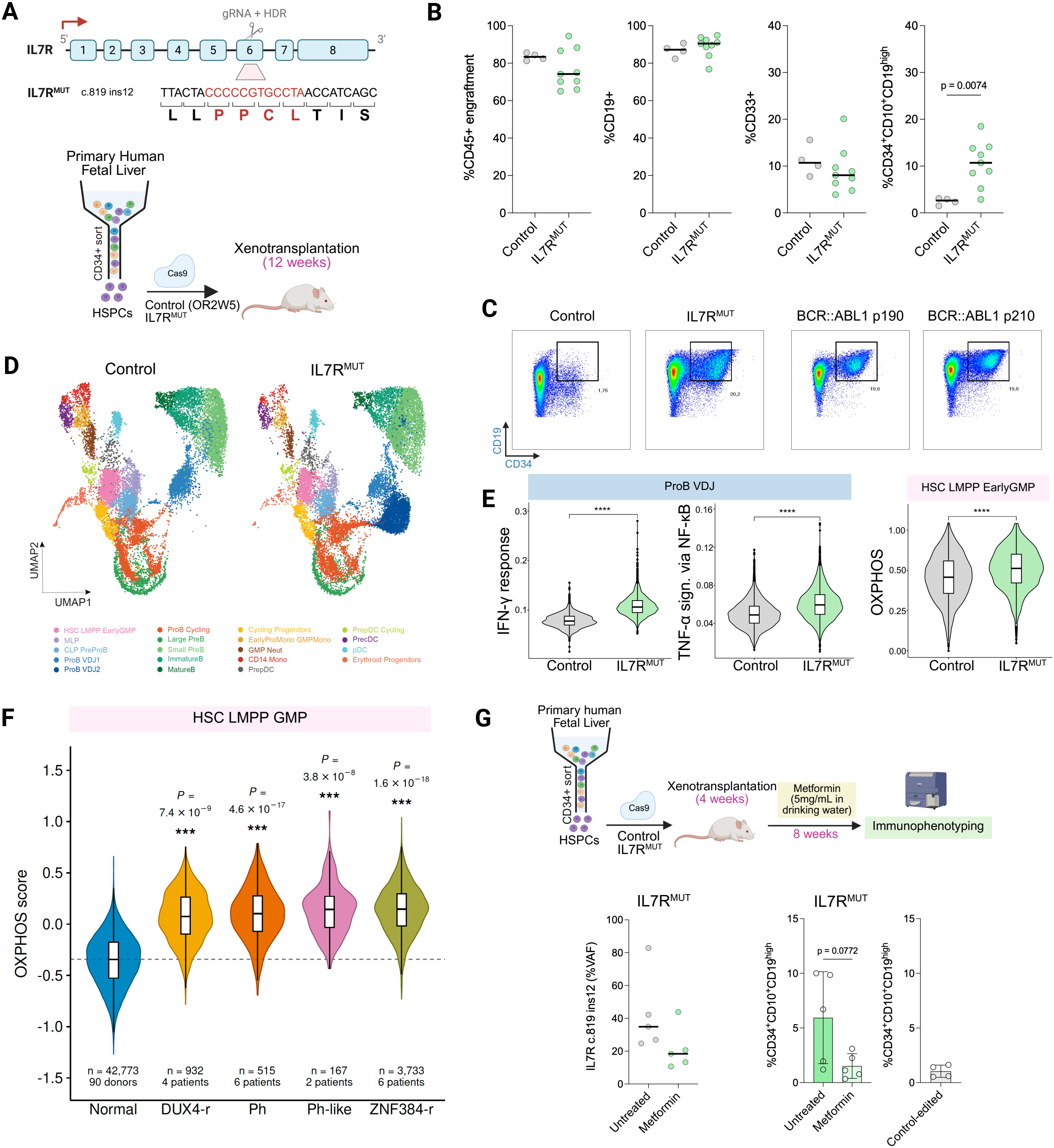
A convergent preleukemic state in *IL7R*-mutant Ph-like B-ALL. **(A)** Top, schematic of the *IL7R* locus showing the gRNA cut site and HDR template used to introduce the recurrent c.819ins12 insertion in exon 6 (*IL7R*^MUT^), with the inserted sequence and encoded amino acids (PPCL) highlighted in red. Bottom, experimental overview. FL CD34^+^ HSPCs were edited with control (OR2W5) or *IL7R*^MUT^ and xenotransplanted into NSG mice for 12 weeks. **(B)** Human CD45^+^ engraftment, CD19^+^ B-lymphoid output, CD33^+^ myeloid output and frequency of CD34^+^CD10^+^CD19^high^ preleukemic cells in the bone marrow of control and *IL7R*^MUT^ xenografts. Each dot represents one mouse; horizontal lines indicate mean. P value was calculated by unpaired t test. **(C)** Representative flow cytometry plots of CD19 and CD34 expression in total human CD19^+^ B cells from control, *IL7R*^MUT^, *BCR::ABL1* p190 and *BCR::ABL1* p210 FL xenografts. Gates indicate the CD34^+^CD10^+^CD19^high^ preleukemic population. **(D)** UMAP of scRNA-seq data from control and *IL7R*^MUT^ xenografts, using the cluster annotation defined in Fig. 2B. Bone marrow from 2 mice per condition was pooled, and following mouse cell depletion, human CD45^+^ cells were sorted and enriched for the primitive CD34^+^CD38^−^ fraction, as in Fig. 2 (control, 18071 cells; *IL7R*^MUT^, 18828 cells). **(E)** Violin plots of IFN-γ response and TNF-α signaling via NF-κB module scores in ProB VDJ cells (left) and OXPHOS module score in HSC LMPP Early GMP cells (right) from control and *IL7R*^MUT^ xenografts. **** P < 0.0001 by two-sided Mann-Whitney U test. **(F)** OXPHOS module score in HSC/LMPP/GMP cells from patients with *DUX4*-rearranged, Ph^+^, Ph-like and *ZNF384*-rearranged B-ALL, compared with HSC/LMPP/GMP cells from normal donors (*19*). The number of cells and patients (donors) is indicated for each group. P values were calculated with a linear mixed model (score ∼ group + (1 | sample)) comparing each B-ALL subtype with healthy controls in HSC/MPP/LMPP/GMP cells (emmeans treatment-versus-control contrasts), with Benjamini-Hochberg correction across subtypes versus normal. **(G)** Top, experimental overview. FL CD34^+^ HSPCs were edited with control or *IL7R*^MUT^ and xenotransplanted into NSG mice. Four weeks after transplantation, mice received metformin (5 mg/mL in drinking water) or untreated water for 8 weeks. Bottom left, *IL7R* c.819ins12 variant allele frequency (VAF) in the bone marrow of untreated and metformin-treated *IL7R*^MUT^ xenografts. Bottom right, frequency of CD34^+^CD10^+^CD19^high^ cells (out of CD45^+^CD34^+^) in untreated and metformin-treated *IL7R*^MUT^ xenografts, with control-edited xenografts shown as a reference. Each dot represents one mouse; bars indicate mean ± s.d. P value was calculated by unpaired t test.

We then projected the OXPHOS score onto additional high-risk B-ALL subtypes enriched for multipotent states (*19*). The gradient seen in Ph^+^ patients, highest in the HSC/LMPP/GMP compartment and declining through early lymphoid to ProB, was also present in Ph-like, *ZNF384*-rearranged and *DUX4*-rearranged B-ALL, and in each case exceeded the corresponding compartment in healthy individuals (Fig. 5F and Fig. S10J). Elevated OXPHOS in the primitive compartment is therefore shared across genetically diverse, lineage-plastic subtypes rather than specific to any single fusion. Treating *IL7R*-edited xenografts with metformin produced a trend toward reduction in the CD34^+^CD10^+^CD19^high^ ProB population and in the frequency of the *IL7R* c.819ins12 variant (Fig. 5H) and partially corrected the lymphoid-bias (Fig. S10K). These findings define a convergent, targetable preleukemic state, marked by HSC-intrinsic OXPHOS dependence, that precedes transformation across genetically diverse high-risk B-ALL subtypes.

## DISCUSSION

Endogenous CRISPR/Cas9 induction of Ph^+^ and Ph-like founder alterations in human primary HSPCs across developmental stages establishes a human lymphoid preleukemic state, defined by expansion of immunophenotypically, transcriptionally and epigenetically distinct ProB population without an increase in leukemia-initiating capacity. This population arises from a founder-altered HSC compartment that is both the cell of origin and a persistent preleukemic reservoir, and that sustains an inflammatory program in its progeny while relying on OXPHOS itself. Pharmacological OXPHOS inhibition depleted the preleukemic clone without detectable effect on normal hematopoiesis and left the transformed compartment unchanged, indicating a vulnerability that exists before transformation and is lost after it. The same OXPHOS-high signature extends across HSCs from molecularly distinct, multipotent B-ALL subtypes. Together, these findings functionally define a preleukemic state in human B-ALL and identify its stem cell reservoir as a therapeutic target in molecular MRD-positive disease.

Across four developmental contexts, BCR::ABL1-driven transformation was not dictated by isoform identity alone, as earlier work had suggested (*15*, *40*). CML-like myeloid transformation occurred only with p210 in the adult bone marrow, while both isoforms established a lymphoid preleukemic state in every other context. The same isoform remodeled HSC chromatin accessibility differently depending on developmental stage, and only in adult cells did p210 combine retained CEBP accessibility with loss of IKZF1 and EBF1 accessibility. We propose that myeloid transformation by BCR::ABL1 requires both a developmentally primed epigenetic state and an oncogenic lesion able to exploit it. Adult HSCs carry myeloid-associated chromatin priming (*41*), and CEBPA is a central determinant of the fetal-to-adult HSC switch (*42*), so CEBP-dependent differences across development may set the permissiveness to p210-driven myeloid transformation.

The preleukemic ProB population was defined by an inflammatory program enriched for TNF-α signaling and IFN responses. Wild-type HSCs exposed to preleukemic cells responded strongly to inflammation, whereas founder-altered HSCs downregulated TNF-α signaling, indicating that the preleukemic compartment adapts to a milieu it sustains in its own progeny. This parallels clonal hematopoiesis, where mutant HSCs attenuate their responsiveness to inflammatory stress (*34*, *35*, *43*), and positions the lymphoid preleukemic HSC as an inflammation-adapted reservoir that reshapes competing wild-type hematopoiesis. The model fits epidemiological evidence linking childhood B-ALL to early-life infection. Inflammatory cytokines are elevated in neonatal blood spots of children who later develop B-ALL (*44*), coincident with the prenatal window in which founder fusions are acquired (*6*, *8*, *9*, *11*), and TNF-α signaling was highest in fetal liver-derived preleukemic cells in our model. Since postnatal infection or microbiome disruption converts a silent preleukemic clone into overt disease in mouse models (*7*, *45*, *46*), sustained exposure to infection-associated cytokines may both maintain the inflammation-adapted preleukemic reservoir and prolong RAG and AID activity in the expanded ProB compartment (*47*, *48*), increasing opportunity for a transforming second hit.

A subset of B-ALLs, particularly those driven by *BCR::ABL1*, *ZNF384*, *KMT2A* or *DUX4* rearrangements, arise from or retain features of a multipotent origin, and that character carries independent prognostic value (*2*, *19*). In multilineage Ph^+^, and Ph-like disease this is directly visible, with the founder fusion detected outside the lymphoid blast compartment and persisting under TKI therapy (*38*, *49*, *50*). Our model supplies a genetically defined system in which the HSC is the cell of origin of this multipotent preleukemic state and shows that its defining character is present before transformation and is developmentally patterned. The multipotent, poor-prognosis phenotype of these subtypes may therefore be inherited from the developmental context of the cell of origin rather than acquired during transformation.

Preleukemic HSCs depend on OXPHOS for their persistence. Metformin limited expansion of the preleukemic ProB population in vivo, consistent with depletion of the founder-altered HSC compartment that sustains it, since these ProB cells lack self-renewal of their own. Metformin likewise reduced the *BCR::ABL1*^+^ fraction in HSCs from multilineage Ph^+^ patients ex vivo. This OXPHOS-high state was not confined to *BCR::ABL1* but extended to HSCs from other multipotent B-ALL subtypes, suggesting that OXPHOS inhibition, with metformin or with more specific complex 1 inhibitors, could deplete the preleukemic reservoir that underlies persistent molecular positivity across these subtypes. The same principle is emerging in myeloid disease, where *DNMT3A*-mutated clonal hematopoiesis has recently been targeted therapeutically in pre-clinical studies (*36*, *37*).

These findings recast molecular MRD positivity as a persistent reservoir with dependencies of its own. As TKIs and CD19-directed immunotherapy increasingly clear the leukemic blast without reaching its cell of origin, targeting the preleukemic HSC may offer a route to preventing relapse and, ultimately, transformation itself.

## ACKNOWLEDGEMENTS

This work was supported by US National Institutes of Health (NIH) grants R01CA292503, R01CA290681 and R21CA301237, by a V Foundation for Cancer Research Grant (V2024-015), by an Alex’s Lemonade Stand Foundation ‘A’ Award (22-25847), by a CURE Childhood Cancer Translation to CURE Award (T2C), by an Andrew McDonough B+ Foundation Childhood Cancer Research Grant and by an Edward P. Evans Foundation Discovery Research Grant to E.W. In addition, E.W. is a Pew-Stewart Scholar supported by the Pew-Stewart Scholars Program for Cancer Research. E.W. and S.K.T. are supported by a Blood Cancer United, formerly The Leukemia & Lymphoma Society, Specialized Center of Research Program Grant (7039-25). M.Q.A. is supported by a Postdoctoral Fellowship from the American Cancer Society and was supported by the Rally Foundation. This work was supported in part by the Bioinformatics for Next Generation Sequencing (BiNGS) shared resource facility of the Tisch Cancer Institute at the Icahn School of Medicine at Mount Sinai, which is partially supported by US NIH Cancer Center Support grant P30CA196521. This work was also supported in part through the computational and data resources and staff expertise provided by Scientific Computing and Data at the Icahn School of Medicine at Mount Sinai and supported by the Clinical and Translational Science Awards (CTSA) grant UL1TR004419 from the National Center for Advancing Translational Sciences. Research reported in this publication was also supported by the Office of Research Infrastructure of the NIH under award numbers S10OD026880 and S10OD030463. In accordance with NIH Guide Notice NOT-OD-26-028, effective 22 January 2026, no NIH funds were used for research involving human fetal tissue from elective abortions on or after that date. Analysis of data generated before that date continued under NIH support, as permitted by NIH OPERA staff guidance (25 February 2026).

We thank Z, Rachel Chen, Kai Nie and Seunghee Kim-Schulze from the Human Immune Monitoring Center (Mount Sinai) for single-cell library generation; Zayna Diaz for assistance with sample processing; Linda Lee and Deniz Demircioglu from the Bioinformatics for Next Generation Sequencing (BiNGS) Shared Resource (Mount Sinai) for computational support; Edgardo Ariztia, Guillermo Villegas and Siu-Hong Ho from the Flow Cytometry CoRE (Mount Sinai) for assistance with flow cytometry; Malgorzata Olszewska for assistance with lentiviral production and ultracentrifugation; Zinedine Hoque and Joann Arandela from the Hematological Malignancies Tissue Bank (Mount Sinai) for providing a subset of biospecimens for this work; Carlos Franco, Lenny Martinez, Chineta Pullin, Kelly Yamada and Jonathan Cohen from the Center for Comparative Medicine and Surgery (Mount Sinai) for support with mouse work; Alan Soto from the Biorepository and Pathology CoRE (Mount Sinai) for assistance with pathology. We thank Jerry Chipuk from the Mitochondrial Analysis Facility. We thank the Developmental Origin of Health and Disease (DOHaD) Biorepository, including Ya-Wen Chen, Mikal Kizilbash, and Meghana Sreenath, and the Birth Defects Research Laboratory (BDRL). We thank members of the Wagenblast lab for their comments on the manuscript.

## AUTHOR CONTRIBUTIONS

**M. Quijada-Álamo**: Conceptualization, formal analysis, validation, investigation, visualization, methodology, supervision, writing. **N. Poddar**: Data curation, software, formal analysis, validation, investigation, visualization, methodology, writing review and editing. **G. Freed**: Formal analysis, validation, investigation, visualization, methodology. **S. Carcamo**: Data curation, software, formal analysis, writing review and editing. **P. Fiore**: Investigation. **K. Wang**: Investigation. **M. Zhang**: Investigation. **L. Kelly**: Investigation. **C. Chao**: Investigation. **N. Ramirez-Sotelo**: Investigation. **J. Chen**: Investigation. **I.G. Martinez**: Investigation. **S. Autar**: Investigation. **S. Saniei**: Investigation. **Z. Hoque**: Investigation. **J. Arandela**: Investigation. **C. Megino-Luque**: Investigation. **J. Tripodi**: Investigation, methodology. **V. Najfeld**: Methodology, resources. **I. Iacobucci**: Resources, data curation. **Q. Gao**: Resources, data curation. **H. Levavi**: Resources, methodology. **Z. Chen**: Methodology. **F. Izzo**: Methodology. **S.K. Tasian**: Resources. **C.G. Mullighan**: Resources. **B.K. Marcellino**: Resources, methodology. **D. Hasson**: Data curation, software, methodology. **E. Wagenblast**: Conceptualization, supervision, funding acquisition, validation, investigation, visualization, project administration, writing review and editing.

## DATA AVAILABILITY

All sequencing data have been deposited in the NCBI Gene Expression Omnibus (GEO) under SuperSeries accession GSE358381, comprising subseries GSE358275 (snATAC) and GSE358276 (scRNA-seq). All other data are available in the article or the supplementary material.

## SUPPLEMENTARY MATERIALS

### METHODS

#### Animal studies

All mouse experiments were approved by the Icahn School of Medicine at Mount Sinai Institutional Animal Care and Use Committee. We confirm that all experiments conform to the relevant regulatory and ethical standards. All xenotransplantations were performed in 8- to 12-week-old NOD.Cg PrkdcscidIl2rgtm1Wjl/SzJ (NSG) female mice (The Jackson Laboratory) that were sublethally irradiated with 230 cGy, 24 hours before transplantation. Littermates were randomly assigned to experimental groups. Human cells were transplanted via intrafemoral injections.

#### Human patient samples

Human fetal liver samples were obtained from elective pregnancy terminations through the Developmental Origins of Health and Disease biorepository at the Icahn School of Medicine at Mount Sinai, with written informed consent and following guidelines approved by the Mount Sinai Institutional Review Board. FL samples were collected between 16 and 21 weeks’ gestation. Human umbilical cord blood samples were obtained from the Upstate New York Cord Blood Bank and the Carolinas Cord Blood Bank with written informed consent, following guidelines approved by the Mount Sinai Institutional Review Board. CD34^+^-enriched HSPCs were processed from pooled CB samples. CD34^+^-enriched HSPCs from pediatric (8-13 years old), young-adult (20 years old), and adult (>35 years old) BM were purchased from Ossium Health. Multilineage Ph^+^ B-ALL samples were obtained from Mount Sinai Hospital. Clinical and molecular data are provided in Table S5.

#### Fetal Liver CD34^+^ HSPC isolation

Fetal liver tissue was finely minced with razor blades and divided between two 50 mL Falcon tubes, each containing 40 mL of prewarmed Iscove’s modified Dulbecco’s medium (IMDM; Thermo Fisher Scientific), 5 mL of collagenase IV (STEMCELL Technologies), and 25 μL of DNase I (10 mg/mL; Roche). Tubes were incubated at 37°C for 30 minutes on rotation. The dissociated tissue was then passed through a 40 μm cell strainer (Thermo Fisher Scientific), and remaining tissue fragments were pressed through the strainer using the rubber plunger end of a 5 mL syringe (BD Biosciences). Cells were centrifuged at 350 × g for 10 minutes. Red blood cells were lysed with 5 mL of ammonium chloride (STEMCELL Technologies) per 50 mL tube for 5 minutes at room temperature, the reaction was stopped with IMDM (Thermo Fisher Scientific) and cells were centrifuged again at 350 × g for 10 minutes. Pellets were pooled and resuspended in 500 μL of MACS auto-running buffer (Miltenyi Biotec), and CD34^+^ cells were enriched with the human CD34 MicroBead kit (Miltenyi Biotec) following the manufacturer’s protocol, using 6-12 LS columns (Miltenyi Biotec) per fetal liver sample depending on pellet size. CD34^+^ cells were cryopreserved in 90% FBS (Cytiva) and 10% DMSO (Sigma) and stored in liquid nitrogen. For some samples, CD34^−^ fetal liver cells were also cryopreserved.

#### Cord Blood CD34^+^ HSPC isolation

Umbilical cord blood samples from multiple donors were pooled and diluted 1:1 with phosphate-buffered saline (PBS). Ficoll-Paque PLUS lymphocyte separation medium (12.5 mL) was added to 50 mL Falcon tubes and 37.5 mL of diluted blood was carefully layered on top. Tubes were centrifuged at 350 × g for 25 minutes at 10°C without brake. The buffy coat was transferred to a new 50 mL tube containing 25 mL of minimum essential medium (MEM) and centrifuged at 350 × g for 10 minutes. After careful removal of the supernatant, 5 mL of ammonium chloride (STEMCELL Technologies) was added to each tube and incubated with rotation for 25 minutes at 4°C. Cells were washed with 20 mL of MEM, centrifuged, and resuspended in 1 mL of MACS auto-running buffer (Miltenyi Biotec). CD34^+^ cells were magnetically labeled and enriched according to the manufacturer’s instructions (Miltenyi Biotec) and cryopreserved in 90% FBS (Cytiva) and 10% DMSO (Sigma) in liquid nitrogen.

#### Primary CD34^+^ subpopulation sort and analysis

CD34^+^ enriched HSPCs were thawed via dropwise addition of thawing medium, consisting of X-VIVO 10 medium (Lonza) with 50% FBS (Cytiva) and DNase I (100 μg/mL, Roche). Cells were centrifuged at 350 × g for 10 minutes and then resuspended in PBS (Cytiva) + 2.5% FBS (Cytiva). CD34^+^ HSPCs were resuspended in 1,000 μL PBS + 2.5% FBS per 5 × 10^6^ cells and stained for 60 minutes at 4°C. To sort bulk CD34^+^ HSPCs, CD45 V500 (1:100, BD Biosciences) and CD34 APC-Cy7 (1:100, BD Biosciences) antibodies were used. For LT-HSCs (CD34^+^CD38^−^CD45RA^−^CD49f^+^CD90^+^), ST-HSCs (CD34^+^CD38^−^CD45RA^−^CD49f^−^CD90^−^), MLPs (CD34^+^CD38^−^CD45RA^+^) and CLPs (CD34^+^CD38^+^CD10^+^), cells were stained with the following antibodies: CD45 V500 (1:100), CD34 APC-Cy7 (1:100), CD38 PE-Cy7 (1:100), CD90 APC (1:50), CD49f PE-Cy5 (1:50), CD45RA FITC (1:50), CD10 BV786 (1:100) (BD Biosciences). After incubation, cells were washed and resuspended in PBS + 2.5% FBS. Cells were filtered and viability stain 450 (BD Biosciences) was added (1:1,000) prior sorting. Cells were sorted using a FACSMelody (BD Biosciences).

#### CD34^+^ HSPC in vitro culture

FACS-sorted CD34^+^ HSPCs were cultured in serum-free X-VIVO 10 medium (Lonza) supplemented with 1% bovine serum albumin (BSA) fraction V (Roche), 1× L-glutamine (Thermo Fisher Scientific), 1× penicillin/streptomycin (Thermo Fisher Scientific), and the following cytokines (Bio-Techne): FLT3 ligand (100 ng/mL), G-CSF (10 ng/mL), Stem Cell Factor (SCF; 100 ng/mL), Thrombopoietin (TPO; 15 ng/mL), and IL-6 (10 ng/mL). Cells were cultured in 96-well round-bottom plates (VWR).

#### CRISPR/Cas9 ribonucleoprotein electroporation of primary human HSPCs

Sorted bulk CD34^+^ HSPCs, or HSCs, MLPs and CLPs, were precultured for 36-48 hours in serum-free X-VIVO 10 medium (Lonza) as previously described (*1*). CRISPR/Cas9 ribonucleoprotein (RNP) electroporation was performed with chemically synthesized gRNAs (IDT), recombinant Cas9 nuclease (IDT), and a 4D-Nucleofector (Lonza). To assemble RNPs, Alt-R CRISPR/Cas9 crRNA and tracrRNA (IDT) were each reconstituted at 200 μmol/L in TE buffer (IDT), mixed 1:1, annealed in a thermocycler at 95°C for 5 minutes and cooled to room temperature. When two gRNAs were used together, as for BCR::ABL1, each crRNA was annealed with the tracrRNA in a single tube at a 1:1 ratio. Each electroporation reaction used 1.2 μL of crRNA:tracrRNA complex, 1.7 μL of Cas9 protein, and 2.1 μL of PBS (Cytiva), combined in a low-binding Eppendorf tube and incubated for 15-20 minutes at room temperature. When multiple genes were targeted in the same reaction, 1.2 μL of each crRNA:tracrRNA complex, 1.7 μL of Cas9 protein, and 0.9 μL of PBS were combined. After incubation, 1 μL of 100 μmol/L electroporation enhancer (IDT) was added, together with 1 μL of 100 μmol/L HDR donor for *IL7R* knock-in.

Precultured cells were washed with prewarmed PBS and centrifuged at 350 × g for 10 minutes. Approximately 3 × 10^5 cells were resuspended in 20 μL of buffer P3 (Lonza) per reaction, added to the RNP complex, mixed gently and transferred to an electroporation chamber (Lonza). Electroporation was performed on the 4D-Nucleofector using program DZ-100. Immediately afterward, 180 μL of prewarmed X-VIVO 10 medium (as above) was added to the chamber, and cells were transferred to a 96-well round-bottom plate and allowed to recover overnight at 37°C. For each electroporation, a small fraction of cells was kept in culture for 5-7 days to confirm on-target editing efficiency.

#### gRNA sequences

gRNAs targeting *BCR* intron 1 (p190), *BCR* intron 13 (p210), *ABL1* intron 1, and *IKZF1* introns 3 and 7 (IK6 deletion) were designed based on naturally occurring breakpoints in Ph^+^ B-ALL cases (*2*). The *IL7R* gRNA was selected as the closest predicted cut site to the recurrent c.819ins12 variant (*3*). gRNAs were designed with Benchling, selecting those with high predicted on-target scores and minimal predicted off-targets. Off-target predictions were cross-validated with Cas-OFFinder (*4*). Two gRNAs targeting the olfactory receptor OR2W5, predicted with the CRoatan algorithm (https://croatan.hannonlab.org/), were used as controls. All gRNA sequences are listed in Table S6.

#### Fluorescence in situ hybridization (FISH)

For in vitro cultures, 5 × 10^5^ control and BCR::ABL1-edited FL CD34^+^ HSPCs were collected at 7, 14 and 21 days after electroporation and washed with PBS. For xenografts, bone marrow cells were depleted of murine cells (Miltenyi Biotec), resuspended in PBS (Cytiva) + 2.5% FBS (Cytiva) and stained with CD45 V500 (1:100, BD Biosciences), CD19 PE-Cy7 (1:100, BD Biosciences) and CD33 BV786 (1:100, BD Biosciences) for 60 minutes at 4°C. After incubation, cells were washed and resuspended in PBS + 2.5% FBS. Cells were filtered and viability stain 450 (BD Biosciences) was added (1:1,000) prior sorting. 2-5 × 10^5^ CD19^+^ or CD33^+^ (out of human CD45^+^) cells were sorted using a FACSMelody (BD Biosciences). Interphase FISH was performed using the BCR::ABL1 Extra Signal (ES) dual-color probe (Abbott Molecular, Des Plaines, IL, USA) according to the manufacturer’s instructions. Two hundred interphase nuclei were manually scored per assay.

#### Methylcellulose colony formation assay

CD34^+^ HSPCs sorted from human fetal liver were cultured in X-VIVO-10 medium (as described above). After 48 hours, cells were subjected to BCR::ABL1 CRISPR/Cas9 RNP electroporation as described. 7 days after electroporation, cells were collected and counted. A subset of 5,000 cells was resuspended in MethoCult H4034 optimum methylcellulose medium (STEMCELL Technologies) and plated in 35 mm cell culture dishes (Day 7 timepoint). The rest of the electroporated cells were kept in liquid culture until subsequent timepoints (Day 14 and 21). Cells in liquid culture were maintained by media changes and splitting every other day to ensure high viability. 11-12 days after methylcellulose plating, individual colonies were picked and genotyped to analyze the CRISPR/Cas9-edited loci. At subsequent time points, cells were plated again on methylcellulose medium as described for day 7. 96 individual colonies per condition were picked, washed with PBS and stored in a 96-well PCR plate (Eppendorf) at −80°C. For genotyping, genomic DNA was isolated from colonies using the Agencourt GenFind V3 kit (Beckman Coulter). The isolation process was performed in 96-well PCR plates (Eppendorf) using a magnetic stand (Thermo Fisher), following the manufacturer’s protocol with the following volume modifications: 50 μL lysis buffer, 2.3 μL of proteinase K, 75 μL magnetic particles, 200 μL wash buffer 1, 125 μL wash buffer 2, and 60 μL TE buffer (IDT) for elution. PCR was used to amplify the CRISPR/Cas9-modified genomic locus. Each PCR contained 23 μL of genomic DNA, 1 μL of forward and reverse primer (10 μmol/L, IDT), and 25 μL of AmpliTaq Gold 360 Master Mix (Thermo Fisher Scientific). The PCR program included: 95°C for 10 minutes, followed by 95°C for 30 seconds, 56°C for 30 seconds, and 72°C for 1 minute (40 cycles) and then 72°C for 7 minutes. BCR::ABL1-positive colonies were scored by running the PCR products through agarose gel electrophoresis.

#### Primary xenotransplantation

Electroporated CD34^+^ HSPCs were allowed to recover overnight at 37°C in a tissue culture incubator. After, cells were transplanted into sublethally irradiated NSG female mice via intrafemoral injection. Mice were anesthetized with isoflurane, and their left knee was secured in a bent position. A 27-gauge needle was used to drill a hole into the left femur, followed by the injection of CRISPR/Cas9-edited HSPCs in 30 μL of PBS using a 28-gauge ½ cc syringe (BD Biosciences). In primary xenotransplantations, 100,000 FL, CB, P-BM or 200,000 A-BM HSPCs were transplanted per mouse. Mice were euthanized 10-12 weeks after transplantation. Engraftment was considered positive if the human CD45^+^ engraftment level in the BM was greater than 1%, with the population presenting as dense clusters rather than dispersed signals. Only mice with confirmed CRISPR/Cas9 on-target editing (i.e. *BCR::ABL1* or IK6 fusion positivity; *IL7R* c.819ins12 variant detection) were included in downstream analyses.

#### Secondary transplantation and Limiting Dilution Assay

Cells harvested from the bone marrow of primary xenografts further validated for fusion or mutation positivity were thawed and subjected to murine cell depletion (Miltenyi Biotec) according to the manufacturer’s instructions. In limiting dilution assays, cells were counted and serially diluted into indicated cell doses for transplantation. Typically, four different cell doses were prepared, with 2-5 mice assigned to each dose group. Engraftment frequency was calculated based on the presence or absence of human CD45^+^ cells in the injected femur of recipient mice 8 weeks post transplantation. Engraftment was considered positive if the human CD45^+^ cells exceeded 1% in the bone marrow and appeared as concentrated clusters rather than dispersed populations. ELDA online software (https://bioinf.wehi.edu.au/software/elda/) (*5*) was used to estimate the stem cell frequency of each condition.

#### Genotyping of xenotransplantation

For each CRISPR/Cas9 electroporation, a subset of cells was cultured in X-VIVO 10 medium (as described for CRISPR/Cas9 RNP electroporation) for 5-7 days to validate editing efficiency. To assess editing in each xenograft, genomic DNA was isolated from bulk bone marrow cells, and the targeted locus was PCR amplified (as described for the methylcellulose colony formation assay). *BCR::ABL1* fusion positivity was determined by PCR with a forward primer in *BCR* and a reverse primer in *ABL1*, such that amplification occurs only in the presence of the fusion. Similarly, the IK6 deletion was detected using a forward primer in *IKZF1* intron 3 and a reverse primer in *IKZF1* intron 7, which amplifies only upon deletion of the intervening region. Control-edited samples, which carry a deletion between the two *OR2W5* gRNA cut sites, were likewise genotyped by PCR across the targeted locus. PCR products were resolved by gel electrophoresis and deletion was confirmed by a shft in amplicon size. For the *IL7R* c.819ins12 knock-in, *IL7R* exon 6 was PCR amplified and Sanger sequenced, and insertion efficiency was quantified from the chromatograms using ICE analysis (https://ice.editco.bio/<u>#/</u>). Primer sequences are listed in Table S6.

#### Flow cytometry

For xenografted cells, bone marrow from the left and right femurs of each NSG mouse was flushed with 1 mL of staining buffer (PBS + 2.5% FBS). Cells were centrifuged at 350 × g for 10 minutes and resuspended in 500 μL of staining buffer. For antibody staining, 50 μL of cells per sample were mixed with 50 μL of antibody mix and incubated for 60 minutes at 4°C, protected from light. After staining, cells were washed once with staining buffer and resuspended in 250 μL of staining buffer. A 25 μL aliquot of each sample was transferred to a 96-well PCR plate (Eppendorf) and stored at −80°C for genotyping, and the remaining cells were used for flow cytometry analysis. All antibodies were obtained from BD Biosciences or Beckman coulter (clones and catalog numbers are listed Table S7). Three antibody panels were used. The lymphoid panel, applied to all xenografts, comprised CD45 V500, CD34 APC-Cy7, CD19 PE-Cy7, CD10 APC, CD20 PE-Cy5, CD3 FITC, CD33 BV711, GlyA PE, and CD71 BV650 (all 1:100). The myeloid panel, applied to the A-BM primary xenografts, comprised CD45 V500, CD34 APC-Cy7, CD19 PE-Cy7, CD33 BV711, CD66b FITC, CD14 APC, CD123 BV650, CD26 BV412 and CD16 PE (all 1:100). The HSC panel to characterize the HSPC compartment of primary xenografts comprised CD45 V500 (1:100), CD34 APC-Cy7 (1:100), CD38 PE-Cy7 (1:100), CD90 APC (1:50), CD49f PE-Cy5 (1:50), CD45RA FITC (1:50), and CD10 and CD19 BV786 (1:100). All samples were acquired on a FACSFortessa (BD Biosciences), and data were analyzed with FlowJo (BD). Population frequencies refer to the human CD45^+^ fraction unless otherwise stated.

#### Cellular morphology

Murine cells were depleted from primary xenograft bone marrow using the mouse cell depletion kit (Miltenyi Biotec). Cells were stained for 15 minutes at 4°C and passed through an LS column (Miltenyi Biotec) to isolate human cells. Human cells were cytospun onto glass slides using the EZ Double Cytofunnel and the CytoSpin 4 instrument (Thermo Fisher Scientific) at 112 × g for 10 minutes with medium acceleration. Slides were air-dried overnight, fixed with methanol for 5 minutes, and stained with hematoxylin and eosin (H&E). To assess a CML-like phenotype, slides were evaluated for expansion of the myeloid lineage with the full spectrum of granulocytic maturation (myelocytes, metamyelocytes, band, and segmented neutrophils), together with a blast fraction below that required for acute leukemia, consistent with chronic-phase CML (*6*, *7*). Cells were visualized using a ZEISS Axio Imager Z2(M) microscope equipped with a 63× oil objective.

#### Sequential electroporation of IK6 and development-specific candidate genes in primary HSPCs

To introduce the IK6 deletion on top of *BCR::ABL1* isoforms, primary human fetal liver CD34^+^ HSPCs were sorted and cultured for 36-48 hours in serum-free X-VIVO 10 medium as described above. Cells were then subjected to a first CRISPR/Cas9 RNP electroporation with either control gRNAs or the *BCR::ABL1* p190 or p210 gRNAs (as described in CRISPR/Cas9 ribonucleoprotein electroporation of primary human HSPCs). Cells were allowed to recover overnight at 37°C, and the following day a second electroporation was performed with the two *IKZF1* gRNAs (introns 3 and 7) to generate the IK6 deletion, using the same RNP preparation and electroporation conditions. Cells were allowed to recover overnight after the second electroporation and were transplanted intrafemorally into female NSG mice the following day. Because of the cell loss associated with sequential electroporation, 200,000 cells were injected per mouse. A fraction of cells from each condition was cultured for 7 days after electroporation for genotyping. Xenografted mice were analyzed 12 weeks after transplantation.

#### scRNA-seq, 5’BCR and snATAC-seq library generation

Cryopreserved bone marrow cells from primary xenografts were thawed as described above, and human cells were isolated using the mouse cell depletion kit (Miltenyi Biotec). Cells were stained with CD45 V500, CD34 APC-Cy7, CD38 PE-Cy7 and CD19 BV786 (all 1:100) in PBS + 2.5% FBS for 60 minutes at 4°C, protected from light. Fixable Viability Stain 450 (1:1,000) was added 10 minutes before sorting and viable cells were sorted on a FACSMelody (BD Biosciences). Unless otherwise indicated, the sorted population consisted of 10% CD34^+^CD38^−^ cells, 20% bulk CD34^+^ cells and 70% bulk CD45^+^ cells. Approximately 1 × 10^5^ cells per sample were submitted for scRNA-seq and 3-5 × 10^5^ cells per sample for scATAC-seq library generation. For the mixing experiment, BFP^+^ and GFP^+^ cells were sorted simultaneously, and each population consisted of 50% CD34^+^ cells and 50% bulk CD45^+^ cells. Bone marrow from 2-3 mice of the same cohort was pooled for each sample. Viability of single cells was assessed using Acridine Orange/Propidium Iodide viability staining reagent (Nexcelom), and debris-free suspensions of >80% viability were deemed suitable for experiments. The Chromium 10x Genomics 5′ gene expression (GEX) version 2 protocol was used for scRNA-seq. Briefly, gel beads in emulsions (GEM) were generated on the sample chip using the Chromium X system. Barcoded cDNA was extracted from the GEMs following post-GEM reverse transcription cleanup and amplified for 12 cycles. For GEX library preparation, amplified cDNA was fragmented and subjected to end repair, poly(A) tailing, adapter ligation, and 10x-specific sample indexing, following the manufacturer’s protocol. For BCR V(D)J libraries, the cDNA was used as a template and the specific variable regions (V, D, and J regions) from each BCR locus are amplified and indexed following the manufacturer’s (10x Genomics) protocol. The GEX and BCR libraries were quantified using TapeStation (Agilent) and Qubit (Thermo Fisher Scientific) and sequenced in paired-end mode on a NovaSeq 6000 instrument (Illumina), targeting a depth of 25,000 reads per cell for GEX and 5,000 reads per cell for BCR following parameter: 28/10/10/90. Raw FASTQ files were aligned to the GRCh38 reference genome (2020-A) using Cell Ranger version 5.0.1 (10x Genomics). snATAC-seq was performed using the 10x Genomics Chromium Next GEM Single Cell ATAC Reagent Kit version 1.1, following the manufacturer’s protocol. Briefly, cells were washed and resuspended in nuclei lysis buffer [10 mmol/L Tris HCl (pH 7.4), 10 mmol/L NaCl, 3 mmol/L MgCl2, 0.1% Tween-20, 0.1% Nonidet P40 substitute, 0.01% digitonin, 1% BSA; 10x Genomics] and incubated on ice for 4 to 5 minutes, followed by the addition of chilled wash buffer [10 mmol/L Tris HCl (pH 7.4), 10 mmol/L NaCl, 3 mmol/L MgCl2, 1% BSA, 0.1% Tween-20; 10x Genomics]. Nuclei were pelleted by centrifugation, resuspended in 1× diluted nucleus buffer (10x Genomics), and counted using the Acridine Orange/Propidium Iodide viability staining reagent on a Cellometer Auto2000 automated cell counter (Nexcelom). The nuclei suspensions were incubated in a Transposition Mix (10x Genomics), which simultaneously cuts accessible chromatin regions and inserts a short DNA adapter sequence to the end of the DNA fragments. GEMs were subsequently generated by combining barcoded gel beads, transposed nuclei, a master mix, and partitioning oil on a Chromium Next GEM Chip H, using Chromium X (10x Genomics). Upon GEM generation, a barcoding process was achieved within the droplets in which (i) an Illumina P5 sequence, (ii) a 16 nt 10× Barcode, and (iii) a Read 1 (Read 1N) sequence were attached to the DNA fragments via PCR. The transposed and amplified DNA fragments were cleaned up using SPRIselect and processed to incorporate indexing primers for library preparation. The libraries were sequenced in a paired-end fashion on a NovaSeq 6000 sequencer (Illumina) at 25,000 reads per nucleus with the following parameter: 50/8/16/50.

#### scRNA-seq data quality control and preprocessing

Sequencing reads were processed with Cell Ranger multi v7.0.1 (10x Genomics; RRID:SCR_017344) (*8*), which aligned gene-expression reads to the GRCh38 human reference (10x Genomics 2020-A) and produced filtered, barcode-resolved UMI count matrices. BCR reads were assembled against the 10x Genomics V(D)J reference (vdj_GRCh38_alts_ensembl 5.0.0). Downstream analysis was carried out with Seurat v4.0.3 (RRID:SCR_016341) (*9*). Genes detected in fewer than 3 cells were removed. Cells were kept if they had more than 1,000 UMIs, more than 400 detected genes and less than 15% of UMIs from mitochondrial genes. Counts in each cell were scaled to 10,000 UMIs and log transformed with a pseudocount of 1 (LogNormalize). The 2,000 most variable genes were selected with the vst method of FindVariableFeatures, and counts were scaled using the ScaleData function.

#### scRNA-seq data dimensionality reduction and integration

Principal component analysis was run on the 2,000 highly variable genes with RunPCA. To correct for batch effects, the 27 libraries were integrated with Harmony v0.1.0 (*10*) using sequencing batch as the covariate, and the first 30 Harmony components were used for all downstream steps. A k-nearest-neighbor graph was built with FindNeighbors, UMAP embeddings were computed with RunUMAP, and cells were clustered with the Louvain algorithm FindClusters at a resolution of 1.6. Cells from *IL7R*-mutant and the in vivo mixing datasets were then projected into the *BCR::ABL1* UMAP with Seurat. Anchors were identified with FindTransferAnchors and cells were mapped and labeled with MapQuery using a UMAP model built from the first 30 Harmony components of the reference.

#### scRNA-seq data cell type annotation and differential biomarker analysis

To annotate clusters, cells were projected with Symphony v.0.1.0 (*11*) onto the B-cell development reference map (*12*) (https://github.com/andygxzeng/b_development_map ) and BoneMarrowMap human hematopoietic reference v.0.1.0 (*13*) (github.com/andygxzeng/BoneMarrowMap), with sequencing batch as the query covariate. Cell types were predicted by k-nearest-neighbor classification and cells not annotated by the B-cell development map kept their BoneMarrowMap label. Each cluster was labeled from the composition of projected cell types among its cells. Marker genes and differentially expressed genes were identified with the Wilcoxon rank-sum test in Seurat (FindAllMarkers and FindMarkers), including genes detected in at least 10% of cells in either group and downsampling each group to at most 1,000 cells. Genes with Bonferroni-adjusted p < 0.01 and |log2 fold change| > 0.2 (markers) or > 0.15 (between-condition comparisons) were considered significant. Up- and down-regulated genes were tested separately for over-representation of MSigDB Hallmark gene sets (*14*) with clusterProfiler enricher (*15*) (Benjamini-Hochberg correction, gene sets of 10-500 genes), and enriched pathways were shown as dot plots and heatmaps. Differences in cell type abundance between conditions were tested within each tissue with scProportionTest (*16*), a permutation test on cell type proportions. Cell types with FDR < 0.05 and |log2 fold difference| > 0.58 were considered significant. Gene set activity in individual cells was scored with AUCell (*17*), which calculates the area under the recovery curve for each gene set from each cell’s gene expression ranking.

#### Pseudotime and cell cycle analysis

Developmental trajectories were inferred for all cells in the batch-corrected Harmony embedding with Slingshot (*18*), using the annotated cell types as clusters. The HSC/LMPP/EarlyGMP cluster was set as the root (start.clus), and curves were fit with extend = “n” and stretch = 0 so that they were not extrapolated beyond terminal clusters. For display, the minimum spanning tree was projected onto the UMAP, with each cluster drawn at the median UMAP coordinate of its cells and classed as the origin, an internal node or an endpoint (a cluster with one connection). Each cell was assigned the pseudotime of the lineage with its highest Slingshot curve weight. Cells were then plotted by assigned pseudotime against cell type, with cell types ordered by median pseudotime. Cell cycle phase was assigned to each cell with the Seurat function CellCycleScoring, applied to the log-normalized integrated data. Each cell received S and G2/M module scores and was assigned to the phase with the higher score, or to G1 when both scores were below 0. Phase was shown on the UMAP, and the proportion of cells in each phase was calculated for every annotated cell type.

#### 5’ BCR sequencing analysis

BCR contigs assembled by Cell Ranger were matched to gene-expression cells by sample-prefixed barcode. Clonotypes were called with scRepertoire (v2.0.5) (*19*) from filtered contigs (cell-associated, high-confidence, full-length and productive) using combineBCR(call.related.clones = FALSE) and combineExpression(cloneCall = “strict”, chain = “IGH”), so that a clone is an exact match on IGHV gene and IGH CDR3 amino-acid sequence. Related-clone clustering was disabled because pro-B cells precede somatic hypermutation, and cells without a productive IGH contig were excluded. ProB VDJ 2 cells from BCR::ABL1 p190 (n = 697 clone-bearing cells) and p210 (n = 1,045) were compared with ProB VDJ 1 cells from Control (n = 666), with tissues pooled within each group. Clone size was reported as the percentage of clone-bearing cells in clones of 1, 2 or ≥3 cells. IGHV family usage was reported as the percentage of clonotypes in IGHV1–7, assigned from each clonotype’s first listed IGHV gene. To assess IGH rearrangement, unfiltered contigs (all_contig_annotations.csv; cell-associated and high-confidence, regardless of productivity) were assigned to a locus by their first called segment (V, J, C, then D). IGH-detected cells were classified as complete V-D-J (at least one IGH contig with a called V gene) or incomplete (J gene only, with no V or D gene); no D-J-only cells were observed. Analyses were performed in R 4.2.0, and figures were made with ggplot2.

#### snATAC-seq data processing

Reads from snATAC-seq libraries were aligned to the GRCh38 reference (refdata-cellranger-arc-GRCh38-2020-A-2.0.0) and converted to fragment files with Cell Ranger ATAC v2.1.0 (10x Genomics). Downstream analysis was performed with Signac v1.10.0 (*20*) and Seurat v4.3.0. For each library, peaks were called on all cells together with MACS2 v2.2.9.1 (*21*) through the Signac CallPeaks function. Peaks with fold enrichment > 3 and a summit −log10 p ≥ 10 were kept, restricted to standard chromosomes and to widths of 20-1,500 bp, and peaks overlapping ENCODE blacklist regions (*22*) were removed. Doublets were scored with ArchR v1.0.2 [Granja et al.] (addDoubletScores), and cells in the top 5% of doublet enrichment were removed. Cells were kept if they had 3,000-30,000 fragments in peaks, more than 20% of fragments in peaks, a blacklist ratio below 0.05, a nucleosome signal below 4 (NucleosomeSignal) and a TSS enrichment score above 4 (TSSEnrichment). Peaks from all libraries were merged into a common set, and counts were normalized with term frequency-inverse document frequency (TF-IDF). Latent semantic indexing was performed by singular value decomposition of the TF-IDF matrix using all peaks, and the first LSI component was excluded because it correlated with sequencing depth. Libraries were integrated with Harmony v0.1.1 on the LSI embedding with library as the covariate, and LSI components 2-30 were used for the neighbor graph, UMAP and clustering. Vertebrate CORE motif position frequency matrices were obtained from JASPAR 2020 (*23*) and added with AddMotifs, and per-cell motif accessibility was computed with chromVAR v1.22.1 (*24*) (RunChromVAR). Differential motif activity between conditions was assessed within each cluster using a two-sided Wilcoxon rank-sum test on chromVAR deviation z-scores (Seurat FindMarkers). Only clusters containing at least three cells per condition were tested. P-values were adjusted using the Bonferroni correction. Motifs were considered differentially active if they had an adjusted P-value less than 0.01 and an absolute difference in mean deviation z-score greater than 0.25.Cell types were assigned by label transfer from the scRNA-seq dataset: gene activity scores were computed from accessibility (GeneActivity), anchors were found with FindTransferAnchors (CCA), and labels were transferred with TransferData weighted by LSI components 2-30.

#### Gene regulatory network inference with SCENIC+

Enhancer-driven gene regulatory networks (eRegulons) were inferred with SCENIC+ (*25*) (scenicplus v1.0a1, pycisTopic v2.0a0, pycistarget v1.0a2), integrating the snATAC-seq and scRNA-seq data. Cells of each annotated cell type were grouped into metacells of 10 cells per modality, paired by cell type. A cisTopic object was built from the Signac peak-by-cell count matrix. Topics were modelled with collapsed Gibbs sampling LDA (500 iterations, α = 50 per topic, η = 0.1), and the 40-topic model was selected. Candidate enhancer region sets were taken from topics (Otsu thresholding and the top 3,000 regions per topic) and from differentially accessible regions per cell type and per condition and cell type (imputed accessibility, adjusted p < 0.05, fold change > 1.5). Motif enrichment was tested with cisTarget and DEM against the SCENIC+ hg38 SCREEN v10 clustered motif databases (cisTarget NES ≥ 3 and AUC threshold 0.005; DEM adjusted p < 0.05 and log2 fold change ≥ 1), using direct and orthology-based motif-to-TF annotations. Target genes were searched within 1-150 kb of each region, TF-to-gene and region-to-gene importances were computed with gradient boosting, and eRegulons were built by GSEA (1,000 permutations), requiring at least 10 target genes and |ρ| > 0.05. eRegulon activity was scored per cell with AUCell, and cell type specificity was measured with the regulon specificity score (RSS). Target genes of selected eRegulons were visualized on the scRNA-seq UMAP with the Seurat FeaturePlot function. The direct activator eRegulons (TF+/region+) with the highest RSS in each cell type were shown in a dot plot. For the peak-gene heatmap, region-gene links were taken from the direct activator eRegulons identified by SCENIC+, keeping links with a positive region-gene correlation and importance × |ρ| in the top 50%.

#### ELISA assay

Bone marrow was harvested from primary FL xenografts at 12 weeks after transplantation, and mouse cells were depleted using the Mouse Cell Depletion Kit (Miltenyi Biotec). Human CD33^+^ (25,000 cells) and CD19^+^ (500,000 cells) populations were FACS-sorted from each xenograft on a BD FACSMelody. CD33^+^ cells were plated in X-VIVO 10 medium (Lonza) supplemented with 1% bovine serum albumin (BSA) fraction V (Roche), 1× L-glutamine, 1× penicillin/streptomycin (Thermo Fisher Scientific), and the following cytokines (Bio-Techne): FLT3 ligand (100 ng/mL), G-CSF (10 ng/mL), stem cell factor (SCF; 100 ng/mL), thrombopoietin (TPO; 15 ng/mL), and IL-6 (10 ng/mL). CD19^+^ cells were plated in the same base medium supplemented with TPO (15 ng/mL), IL-6 (10 ng/mL), FLT3 ligand (100 ng/mL), SCF (100 ng/mL), and IL-7 (20 ng/mL) to support lymphoid progenitor populations. All sorted cells from each population were plated in a single well in 150 µL medium in 96-well round-bottom plates (VWR) at 37 °C and 5% CO2. After 16 hours, plates were centrifuged and the supernatants were collected and analyzed fresh. TNF-α concentrations were measured using the Human TNF-alpha Quantikine ELISA kit (R&D Systems; catalog no. HSTA00E) according to the manufacturer’s instructions, with each sample run in duplicate. Background from medium-only wells was subtracted, and concentrations were interpolated from the standard curve.

#### In vitro metformin assays

Primary human fetal liver CD34^+^ HSPCs were sorted and cultured for 36-48 hours in X-VIVO 10 medium supplemented with cytokines, as described above. Cells were electroporated with *BCR::ABL1* p190 or p210 gRNAs (5 × 10^5^ cells each) or control gRNAs (1 × 10^6^ cells). The following day, *BCR::ABL1*-edited cells were mixed 1:1 with control-edited cells (p190:control or p210:control) and cultured in X-VIVO 10 with cytokines, with either 500 μM metformin (Cayman Chemical, dissolved in PBS) or vehicle (PBS). Medium containing fresh metformin or vehicle was replaced every three days, at which point cells were also split. After 10 days of treatment, total RNA was isolated from 5 × 10^5^ cells using the RNeasy Micro Kit (Qiagen) according to the manufacturer’s instructions. Seven microliters of RNA were reverse transcribed using the SuperScript VILO cDNA Synthesis Kit (Thermo Fisher Scientific), and cDNA was quantified using the Qubit High Sensitivity assay on a Qubit 4 fluorometer. Quantitative PCR was performed on 20 ng of cDNA using PrimeTime qPCR Probe Assays and PrimeTime Gene Expression Master Mix (IDT) on a QuantStudio 7 Pro (Thermo Fisher Scientific). BCR::ABL1 transcript levels were normalized to HPRT1 and expressed relative to vehicle-treated cells using the ΔΔCt method. Probe and primer sequences are listed in Table S6.

#### In vivo xenograft metformin assays

Primary human FL or A-BM CD34^+^ HSPCs were sorted, cultured for 36-48 hours in X-VIVO 10 medium supplemented with cytokines, electroporated with control, *BCR::ABL1* p190, or *BCR::ABL1* p210 gRNAs as described above, and transplanted intrafemorally into NSG mice the following day. For the *IL7R*-mutant model, FL CD34^+^ HSPCs were edited with control or *IL7R* c.819ins12 knock-in and transplanted in the same manner. Xenografts were allowed to engraft for four weeks, after which mice were block-randomized to receive either metformin (Cayman Chemical) at 5 mg/mL in the drinking water or untreated drinking water. This dose achieves blood concentrations comparable to those reached in humans (*26*, *27*). Drinking water was replaced with fresh metformin solution twice per week throughout the treatment period. To assess whether metformin affects normal engraftment and hematopoiesis, cohorts of control-edited xenografts were also randomized to metformin or untreated water. *BCR::ABL1*-edited mice were treated for six weeks (ten weeks after transplantation) and *IL7R*-edited mice for eight weeks (twelve weeks after transplantation), after which mice were euthanized, and bone marrow was analyzed by flow cytometry as described above. For *IL7R*-edited xenografts, *IL7R* variant allele frequency was determined as described in the Genotyping section.

#### Mitotracker assay

Primary human FL CD34^+^ HSPCs were sorted and cultured for 36-48 hours in X-VIVO 10 medium supplemented with cytokines, then electroporated with control or *BCR::ABL1* p190 or p210 gRNAs as described above. Cells were maintained in X-VIVO 10 with cytokines for 7 days and split every 2-3 days. Cells were then collected, centrifuged at 350 × g for 10 minutes at room temperature, and washed with staining buffer (PBS with 2.5% FBS). Cells were gently resuspended in 37°C staining buffer containing MitoTracker Green (Thermo Fisher Scientific, 25 nmol/L), CD45 V500 and CD34 APC-Cy7 antibodies (1:100) and incubated at 37°C for 20 minutes. After staining, cells were centrifuged and resuspended in fresh prewarmed staining buffer. Samples were analyzed on a FACSFortessa (BD Biosciences) and data were analyzed with FlowJo. MitoTracker Green signal was quantified within the CD34^+^CD45^+^ population.

#### Seahorse assay

Primary human FL CD34^+^ HSPCs were sorted, cultured for 36-48 hours in X-VIVO 10 medium supplemented with cytokines, and electroporated with control or *BCR::ABL1* p190 or p210 gRNAs as described above. Cells were expanded for 8 days in X-VIVO 10 supplemented with cytokines. On the day of the assay, cells were resuspended in XF RPMI pH 7.4 assay medium (Agilent) supplemented with 1 mmol/L pyruvate, 10 mmol/L glucose, and 2 mmol/L L-glutamine (all from Agilent). Cells were seeded at 200,000 cells/well onto poly-D-lysine-coated (Thermo Fisher Scientific) XF96 plates (Agilent) and centrifuged at 200 × g for 3 minutes. Plates were incubated in a non-CO2 incubator at 37°C for 15 minutes. The Mito Stress assay was performed on an XFe96 analyzer according to the manufacturer’s instructions to measure oxygen consumption rate (OCR) and extracellular acidification rate. OCR was measured three times at baseline and after sequential injection of oligomycin (1.5 μmol/L), carbonyl cyanide-4-(trifluoromethoxy)phenylhydrazone (FCCP, 1 μmol/L), and a combination of rotenone and antimycin A (0.5 μmol/L). After the assay, cells were normalized by lysis with 0.1% Triton X-100 and staining with 0.125 μmol/L YOYO-3 iodide (Thermo Fisher Scientific), followed by overnight incubation in the dark at room temperature. Fluorescence was measured at 599/640 nm (excitation/emission) on a Synergy H1 hybrid multimode microplate reader (BioTek), and fluorescence values were normalized by dividing by the 20% trimmed mean calculated across all wells.

#### Lentivirus production

Lentiviral particles were produced in 293FT cells (Thermo Fisher Scientific) maintained in DMEM supplemented with 10% FBS, 1% penicillin/streptomycin, and 1% L-glutamine. Cells were seeded at 3 × 10^6^ cells per 10 cm dish and, the following day, co-transfected using FuGENE (Promega) with the transfer plasmid (10 μg), psPAX2 packaging plasmid (9 μg), and pMD2.G VSV-G envelope plasmid (3 μg) per dish. Transfer plasmids were pLV[Exp]-SFFV>TagBFP2 and pLV[Exp]-SFFV>EGFP control vectors (used for the mixing experiment) (VectorBuilder). The medium was replaced the following morning with DMEM containing 20% FBS, and the viral supernatant was harvested 36 hours later, filtered through a 0.45 μm filter and concentrated by ultracentrifugation (22,000 rpm, 4°C, 2 hours). Viral pellets were resuspended in X-VIVO 10 medium containing BSA and stored at −80°C. Viral titers were determined by transducing 25,000 primary CD34^+^ HSPCs with serial dilutions of virus and measuring the percentage of fluorescent cells by flow cytometry after 3 days.

#### Transduction of primary HSPCs

CD34^+^ HSPCs were sorted, seeded in 96-well U-bottom plates (200,000 cels/well) and allowed to recover for 24-48 hours in X-VIVO 10 medium supplemented with cytokines. Concentrated virus was added at the dilution that yielded the highest transduction efficiency without affecting cell viability (typically 60-70% fluorescent cells). Cells were spinfected at 2,000 rpm for 90 minutes at 37°C and returned to the incubator. Medium was replaced 12-16 hours post-infection and cells were allowed to recover for 24 hours before flow cytometry sorting of transduced (BFP^+^ or GFP^+^) populations. Sorted cells were subsequently electroporated or transplanted as indicated.

#### In vivo mixing experiment

To assess the effect of *BCR::ABL1*^+^ preleukemic cells on WT human hematopoiesis, FL CD34^+^ HSPCs were sorted (day 0) and split into two groups, transduced on day 1 with BFP or GFP lentivirus as described above. On day 3, BFP^+^ cells were electroporated with control gRNAs and GFP^+^ cells with *BCR::ABL1* p190 gRNAs (described in CRISPR/Cas9 ribonucleoprotein electroporation of primary human HSPCs). On day 4, BFP^+^ and GFP^+^ populations were enriched by FACS and mixed at defined ratios: 100% WT (control-edited, BFP^+^), 50% BCR::ABL1^+^ (GFP^+^) / 50% WT (BFP^+^), or 100% BCR::ABL1^+^ (GFP^+^). A total of 80,000 viable sorted cells per mouse were injected intrafemorally into NSG female mice. Ten weeks after transplantation, bone marrow was harvested, and BFP^+^ or GFP^+^ human cells were sorted for single-cell RNA sequencing.

#### Preleukemic *BCR::ABL1* donor bulk RNA-seq

Bulk RNA-seq data from four healthy-donor pro-B cell samples (ProB001-ProB004) were obtained from Ghebrechristos et *al*. (*28*) (GEO GSE243276). FASTQ files were downloaded from the Sequence Read Archive with the SRA Toolkit (prefetch and fasterq-dump), and sequencing runs from the same sample were concatenated. Reads were processed with the bulk RNA-seq pipeline: adapters and low-quality bases were trimmed with Trim Galore v0.6.6, reads were aligned to GRCh38 (GENCODE v36) with STAR v2.7.5b (*29*) for quality control, and gene-level counts were obtained with Salmon v1.2.1 (*30*). Differential expression between ProB002 and the other three samples (ProB001, ProB003 and ProB004) was tested with DESeq2 (Love et al) (design ∼ condition), and genes with adjusted p < 0.05 and |log2 fold change| > 1 were considered differentially expressed. Genes up-regulated in ProB002 were tested for over-representation of MSigDB Hallmark gene sets with clusterProfiler enricher as described above, and the 10 most significant terms were shown in a dot plot.

#### Multilineage Ph^+^ in vitro OXPHOS inhibition

Viably frozen bone marrow mononuclear cells from patients with multilineage Ph^+^ B-ALL were thawed and stained as described above (Primary CD34^+^ subpopulation sort and analysis). Cells were stained for 60 minutes at 4°C with CD45 V500, CD34 APC-Cy7, CD10 APC, CD38 PE-Cy7, and CD19 BV786 (all 1:100). After staining, cells were washed, filtered and stained with a viability dye (V450, 1:1,000, BD Biosciences). Viable CD34^+^CD38^−^CD19^−^CD10^−^ cells, corresponding to the primitive HSC compartment, were sorted by FACS and plated in 96-well U-bottom plates at 3,000 cells per well in X-VIVO 10 medium supplemented with TPO (15 ng/mL), IL-6 (10 ng/mL), FLT3L (100 ng/mL), SCF (100 ng/mL), and IL-7 (20 ng/mL) to support lymphoid progenitor differentiation. Sorted cells from each patient were split between vehicle (PBS) and 500 μM metformin (Cayman Chemical) or 100nM IACS-010759 (Selleckchem) conditions. Medium containing fresh drug or vehicle was replaced every 2-3 days without disturbing the cells. After 7 days, total RNA was isolated using the RNeasy Micro Kit (Qiagen) and reverse transcribed using the SuperScript VILO cDNA Synthesis Kit (Thermo Fisher Scientific). 20 ng of cDNA were used for qPCR as described above (In vitro metformin treatment). The *BCR::ABL1*/*ABL1* transcript ratio was calculated for each sample and expressed relative to vehicle-treated cells using the ΔΔCt method. Primer and probe sequences are listed in Table S6.

#### scRNA-seq B-ALL primary samples data

A 15-gene OXPHOS signature was defined as the Hallmark oxidative phosphorylation genes that were up-regulated in HSC/LMPP/EarlyGMP cells in all four *BCR::ABL1* isoforms versus Control comparisons in fetal liver and cord blood developmental stages (Table S4). This signature was scored per cell with Seurat AddModuleScore in scRNA-seq data from 89 pediatric B-ALL samples (St. Jude Children’s Research Hospital) and in the healthy reference cells of the BoneMarrowMap B-cell development map. Patient blasts were projected onto the B-cell development map with Symphony, and patient and reference cells were grouped into HSC/MPP/LMPP/GMP, early lymphoid (MLP, CLP and pre-pro-B) and pro-B (pro-B VDJ, pro-B cycling and pre-pro-B cycling) states. Four signature genes (ATP5MC1, ATP5MC3, ATP5MF and ATP5PF) were absent from the reference data, so reference cells were scored on the remaining 11 genes. Patient samples with more than 30 HSC/MPP/LMPP/GMP cells were included, and subtypes with at least two such samples were analyzed (*DUX4*-r, Ph^+^, Ph-like and *ZNF384*-r). Scores were compared between each subtype and controls with a linear mixed model, score ∼ group + (1 | sample), fitted by maximum likelihood with lme4 v1.1.35.5 (*31*). Subtype-versus-control contrasts were estimated with emmeans v1.10.5, and p-values were adjusted with the Benjamini–Hochberg method across states within each subtype, or across subtypes for the HSC/MPP/LMPP/GMP comparison.

#### Statistical analysis

Statistical analysis was performed using GraphPad Prism version 11.1.0. Statistical significance was calculated using two-tailed unpaired t tests, one-way or two-way ANOVA with multiple-comparison correction, as indicated in the figure legends. Other relevant statistical methods are detailed in the corresponding Methods sections and figure legends. For all analyses, P < 0.05 was considered statistically significant.

## SUPPLEMENTARY FIGURE LEGENDS

**Figure S1. Impact of *BCR::ABL1* fusions in human hematopoiesis across development.**

**(A)** Top, CRISPR/Cas9 strategy to induce the endogenous t(9;22) translocation. gRNA1 (*BCR* intron 1) or gRNA2 (*BCR* intron 13), combined with gRNA3 (*ABL1* intron 1), generate the *BCR::ABL1* p190 and p210 fusions, respectively, under the control of the endogenous BCR promoter. Bottom, Sanger sequencing chromatograms across the *BCR* intron 1-*ABL1* intron 1 (p190) and *BCR* intron 13-*ABL1* intron 1 (p210) fusion junctions.

**(B)** Percentage of *BCR::ABL1* p190 (left) and p210 (right) positive colonies at the indicated days after electroporation of FL CD34^+^ HSPCs. Cells were plated in methylcellulose at each time point and 96 individual colonies were genotyped by PCR. Numbers above bars indicate positive colonies out of 96 genotyped.

**(C)** Left, percentage of *BCR::ABL1*-positive cells by FISH in FL CD34^+^ HSPCs in liquid culture at the indicated days after electroporation. Right, representative FISH images of *BCR::ABL1* p190 and p210 cells (*BCR*, green; *ABL1*, red; fusion, yellow).

**(D)** Frequency of CD71^+^ (erythroid), CD3^+^ (T), CD20^+^ (mature B), CD34^+^ (HSPC), CD34^+^CD19^+^ (lymphoid progenitor) and CD34^+^CD33^+^ (myeloid progenitor) cells in the bone marrow of control, BCR::ABL1 p190 and BCR::ABL1 p210 xenografts from each developmental context, as a percentage of human CD45^+^ cells (CD3^+^, CD34^+^, CD34^+^CD19^+^, CD34^+^CD33^+^), CD45^-^ cells (CD71^+^) or CD19^+^ total B cells (CD20^+^). Each dot represents one mouse; horizontal lines indicate mean. n as in Fig. 1B. P values were calculated by one-way ANOVA with Tukey’s multiple-comparisons test; only significant comparisons are shown.

**(E)** Representative flow cytometry plots of CD19 and CD33 expression in human CD45^+^ cells from control, *BCR::ABL1* p190 and *BCR::ABL1* p210 xenografts in each developmental context. Numbers indicate the frequency of CD33^+^ myeloid and CD19^+^ lymphoid cells.

**(F)** Percentage of *BCR::ABL1*-positive cells by FISH in sorted CD19^+^ (lymphoid) and CD33^+^ (myeloid) fractions from FL (left) and A-BM (right) *BCR::ABL1* p190 and p210 primary xenografts.

**Figure S2. Limiting-dilution analysis of *BCR::ABL1*^+^ preleukemia and phenotypes of IK6-driven preleukemia to leukemia transformation.**

**(A)** Left, experimental overview of secondary xenotransplantation at limiting dilution. Mouse cell-depleted bone marrow cells from FL primary xenografts edited with control, *BCR::ABL1* p190 or *BCR::ABL1* p210 gRNAs were transplanted into secondary NSG mice at the indicated cell doses for 8 weeks. Right, number of secondary recipients engrafted out of the number injected at each dose and estimated stem cell frequency for each group. Engraftment was defined as >1% human CD45^+^ cells in the injected femur with a dense cluster population. Stem cell frequencies were calculated with ELDA.

**(B)** Schematic of the *IKZF1* locus (top) and of the IK6 isoform generated by CRISPR/Cas9 deletion of exons 4-7 using two gRNAs in introns 3 and 7 (bottom). The DNA-binding and dimerization domains are indicated.

**(C)** Human CD45^+^ engraftment and frequency of CD19^+^(B), CD33^+^ (myeloid), CD34^+^CD33^+^ (myeloid progenitor), GlyA^+^ (erythroid) and CD71^+^ (erythroid) cells in the bone marrow of FL xenografts edited with BCR::ABL1 p190 or p210 alone or in combination with IK6, as a percentage of human CD45^+^ cells (CD19^+^, CD33^+^, CD34^+^CD33^+^) or CD45^-^ cells (GlyA^+^ and CD71^+^). 10 weeks after transplantation (experiment in Fig. 1G-I). P values were calculated by unpaired Student’s t test between *BCR::ABL1* and *BCR::ABL1* + IK6 groups.

**(D)** Secondary xenotransplantation of mouse cell-depleted bone marrow cells from FL *BCR::ABL1* p210 and *BCR::ABL1* p210 + IK6 primary xenografts with a B-cell leukemic phenotype (3 × 10^6^ cells per mouse; 8 weeks). Human CD45^+^ engraftment (left) and frequency of CD34^+^ cells (right; of CD45^+^ human cells) in the bone marrow of secondary recipients.

**Figure S3. Immunophenotypic characterization of the HSPC compartment and cell of origin of *BCR::ABL1*^+^ preleukemia.**

**(A)** Gating strategy for the identification of CD34^+^CD38^−^ HSCs (CD45RA^−^CD90^+^) and MLPs (CD45RA^+^) within the CD34^+^ compartment. Representative flow cytometry plots from FL control, *BCR::ABL1* p190 and *BCR::ABL1* p210 xenografts are shown, with numbers indicating the frequency of each gate.

**(B)** Gating strategy for LT-HSCs (CD49f^+^) within the CD34^+^CD38^−^CD45RA^−^CD90^+^ HSC population, and ST-HSCs (CD49f^−^) within the CD34^+^CD38^−^CD45RA^−^CD90^−^. Representative plots from FL xenografts are shown.

**(C)** Frequency of CD90^+^CD45RA^−^ HSCs within CD34^+^CD38^−^ cells in xenografts from FL, CB, P-BM and A-BM. Each dot represents one mouse; bars indicate mean ± s.d. P values were calculated by one-way ANOVA with multiple-comparisons test within each developmental context; only comparisons with P < 0.1 are shown.

**(D)** Frequency of CD90^−^CD45RA^+^ MLPs within CD34^+^CD38^−^ cells, as in (C).

**(E)** Frequency of LT-HSCs (CD34^+^CD38^−^CD45RA^−^CD90^+^CD49f^+^) within CD34^+^ cells, as in (C).

**(F)** Frequency of ST-HSCs (CD34^+^CD38^−^CD45RA^−^CD90^−^CD49f^−^) within CD34^+^ cells, as in (C).

**(G)** Cell-of-origin experiment. HSCs (CD34^+^CD38^−^CD45RA^−^CD90^+^), MLPs (CD34^+^CD38^−^CD45RA^+^), and CLPs (CD34^+^CD38^+^CD10^+^) were FACS-purified from FL, edited with *BCR::ABL1* p190 or p210 gRNAs and transplanted into NSG mice at limiting dilution for 10 weeks. Human CD45^+^ engraftment for each population is shown for p190 (left) and p210 (right). Each dot represents one mouse; horizontal lines indicate mean. P values were calculated by one-way ANOVA with multiple-comparisons test.

**(H)** Limiting dilution analysis of the experiment in (G). Tables show the cell dose, the number of mice engrafted out of the number injected, and the estimated stem cell frequency for HSCs, MLPs and CLPs edited with *BCR::ABL1* p190 (left) or p210 (right). Engraftment was defined as >1% human CD45^+^ cells in the injected femur. Stem cell frequencies were calculated with ELDA.

**Figure S4. Single-cell RNA-seq cluster characterization across developmental contexts.**

**(A)** Number of cells analyzed by scRNA-seq (left) and scATAC-seq (right) for each developmental context, genotype and condition (control, *BCR::ABL1* p190, and *BCR::ABL1* p210) from Figure 2A.

**(B)** Dot plot of the top two upregulated marker genes for each cluster of the scRNA-seq dataset used for cluster annotation. Dot size indicates the percentage of cells expressing the gene and color indicates average expression.

**(C)** UMAP feature plots showing expression of the fetal-specific genes *IGF2BP3* and *LIN28B* in each developmental context. Color indicates normalized expression.

**(D)** Heatmap of changes in cell-type abundance in FL, CB, P-BM and A-BM xenografts. Color indicates log2 fold change relative to control for p190 and p210 (and p210 relative to p190), calculated with the scProportion test; * indicates [FDR < 0.05 and |log2FC| > 0.58].

**Figure S5. Single-cell chromatin accessibility analysis of *BCR::ABL1*^+^ preleukemic cells.**

**(A)** UMAP of the combined scATAC-seq dataset from FL and A-BM xenografts, colored by the cell type annotation transferred from the scRNA-seq dataset (Fig. 2B).

**(B)** UMAPs from (A) split by developmental context (FL, top; A-BM, bottom) and genotype (control, *BCR::ABL1* p190 and *BCR::ABL1* p210).

**(C)** Heatmap of changes in cell-type abundance in scATAC-seq data from FL and A-BM xenografts. Color indicates log2 fold change relative to control for p190 and p210 (and p210 relative to p190), calculated with the scProportion test; * indicates [FDR < 0.05 and |log2FC| > 0.58].

**(D)** chromVAR transcription factor (TF) motif deviation z-scores for the top five TF motifs defining each cell type.

**(E)** Comparison of chromVAR TF motif accessibility changes induced by *BCR::ABL1* p190 (left) and p210 (right) relative to developmental stage-matched control in the GMP Neutr cluster of FL (x axis) and A-BM (y axis) xenografts, as in Fig. 4A. Each dot represents a TF motif and is colored by the context(s) in which the change was significant. CEBP family, IKZF1 and EBF1 motifs are highlighted. The dashed line indicates identical changes in both contexts, and r indicates the Pearson correlation coefficient.

**(F)** As in (A), for the MLP/CLP cluster.

**Figure S6. Single-cell transcriptional profile of *BCR::ABL1*^+^ preleukemia.**

**(A)** Number of significantly differentially expressed genes (DEGs) in each cluster for *BCR::ABL1* p190 (left) and p210 (right) compared with control, in each developmental context. Bars indicate downregulated (blue) and upregulated (green) genes. DEGs were defined as [adjusted P < 0.01, |log2FC| > 0.2].

**(B)** Overlap of significantly differentially expressed genes in ProB VDJ 2 cells between FL p190 and p210 xenografts relative to control (top). Hallmark pathways enriched among genes exclusive to p210, shared between isoforms or exclusive to p190 by ORA (bottom). Dot size indicates the number of genes, and color indicates −log10(adjusted P value).

**(C)** UpSet plot showing the overlap of significantly differentially expressed genes in ProB VDJ 2 cells across *BCR::ABL1* isoforms and developmental contexts (p190 and p210 in FL, CB, P-BM and A-BM, each relative to control). Horizontal bars indicate the number of DEGs per comparison, and vertical bars indicate the size of each intersection (filled dots indicate the comparisons contributing to the intersection). The 84 genes commonly dysregulated in all comparisons are listed in Table S3.

**(D)** Hallmark pathway enrichment in ProB Cycling, CLP PreProB, GMP Neut and EarlyProMono cells for p190 and p210 xenografts compared with control, in each developmental context. Color indicates −log10(adjusted P value); * adjusted P < 0.05, ** < 0.01, *** < 0.001. Pathway enrichment was calculated by ORA analysis of significantly upregulated genes.

**Figure S7. Cell cycle, differentiation trajectory, clonality and transcriptomic characterization of BCR::ABL1^+^ preleukemic ProB cells.**

**(A)** Cell cycle phase distribution in the combined scRNA-seq dataset inferred by Seurat cell cycle gene scoring. Top, UMAP colored by inferred cell cycle phase (G1, S, G2/M). Bottom, proportion of cells in each phase for each cluster.

**(B)** Pseudotime analysis of the combined scRNA-seq dataset. Top, UMAP with lineage tree inferred by Slingshot, with origin, internal and endpoint nodes indicated. Bottom, distribution of cells from each cluster along pseudotime; vertical lines indicate the median of each cluster. Pseudotime was inferred with HSC LMPP EarlyGMP as the root cluster, and no curve extension beyond terminal clusters (extend = “n”, stretch = 0)

**(C)** Mean expression of *RAG1*, *RAG2* and *DNTT* in each cluster of the scRNA-seq dataset, shown separately for FL, CB, P-BM and A-BM developmental contexts.

**(D)** Violin plots of *RAG1*, *RAG2* and *DNTT* expression in ProB VDJ cells from control, *BCR::ABL1* p190 and *BCR::ABL1* p210 conditions in each developmental context.

**(E)** Clonal composition of ProB cells from the combined scRNA-seq dataset based on BCR sequencing. Each cell was assigned a clonotype using the CTstrict definition, which combines the V gene and CDR3 sequence of the heavy chain. Cells with a sequence string found in only one cell within a group were classified as singletons, and cells sharing an identical string with at least one other cell in the group were classified as part of an expanded clone.

**(F)** Immunoglobulin heavy chain (IGH) rearrangement status in ProB cells. Numbers next to each group indicate the number of cells with detectable IGH out of the total cells in the cluster. Bars show the percentage of IGH-detected cells with a complete V-D-J rearrangement or with J-only transcripts (no V, no D).

**(G)** IGHV family usage among rearranged IGH clonotypes in ProB VDJ 1 control, ProB VDJ 2 p190 and ProB VDJ 2 p210 cells. Bars show the percentage of clonotypes using each IGHV family.

**Figure S8. Inflammatory programs in *BCR::ABL1*^+^ preleukemic cells and in wild-type cells exposed to them.**

**(A)** Integration of scRNA-seq and scATAC-seq data with SCENIC+. Left, gene expression (z-score); right, chromatin accessibility (z-score) at regions linked to the same genes. Rows indicate gene-region modules (C1-C4; number of genes per module indicated) and columns indicate cells ordered by cell type.

**(B)** Top direct, positively regulated (TF-to-region +, region-to-gene +) regulons (+/+) identified by SCENIC+ for each cell type. Color indicates the direct gene-based regulon enrichment score (AUC), and dot size indicates the direct region-based AUC.

**(C)** UMAPs showing the AUCell enrichment score of ZNF423 (left) and MEF2C (right) regulon target genes and Hallmark pathways (ORA) enriched among the target genes of each regulon (dot size indicates gene count, color indicates −log10 adjusted P value).

**(D)** Volcano plots of differentially expressed genes in ProB VDJ 2 cells from FL *BCR::ABL1* p190 (left) and p210 (right) xenografts relative to control ProB VDJ 1 cells. Genes upregulated in the preleukemic population are shown in red and downregulated genes in blue; IFN-γ response genes are labeled. [Wilcoxon rank–sum test; adjusted p < 0.01, |log2 fold change| > 0.2]

**(E)** FL CD34^+^ HSPCs were edited with control (*OR2W5*), *BCR::ABL1* p190 or *BCR::ABL1* p210 gRNAs and xenotransplanted into NSG mice. After 12 weeks, bone marrow was harvested, mouse cells were depleted, and human CD33+ and CD19+ cells were FACS-sorted and cultured for 16 hours. TNF-α in the supernatants was measured by ELISA. Each dot represents cells sorted from one xenograft. P values were calculated by one-way ANOVA with Tukey’s multiple-comparisons test.

**(F)** TNF-α signaling (top) and IFN-γ response (bottom) module scores in ProB VDJ cells (top) and HSC LMPP EarlyGMP cells (bottom) from control, *BCR::ABL1* p190 and *BCR::ABL1* p210 xenografts from FL, CB, P-BM, and A-BM (*BCR::ABL1* ProB VDJ 2 versus control ProB VDJ 1 cells). P-values were calculated with a linear mixed model of per-cell AUCell scores within each developmental stage (AUCell ∼ group + sorting strategy + (1 | sample)).

**(G)** Hallmark pathway enrichment in each cell type of the mixing-experiment scRNA-seq dataset (Fig. 3E), comparing WT BFP^+^ cells from the mixed group with WT BFP^+^ cells from the 100% WT group. Top, pathways upregulated in WT cells from the mixed group; bottom, pathways downregulated. Color indicates −log10(adjusted P value); * adjusted P < 0.05, ** < 0.01, *** < 0.001. Pathway enrichment was calculated by over-representation analysis. Pathway enrichment was calculated by over-representation analysis of genes up- or down-regulated in each cell type (Wilcoxon rank-sum test, adjusted P < 0.01, |log2 fold change| > 0.2), using a one-sided hypergeometric test (clusterProfiler enrichr) against the MSigDB Hallmark collection, with all genes tested in that cell type as background and Benjamini–Hochberg–adjusted P values; grey tiles indicate cell types not tested.

**Figure S9. OXPHOS dependency of *BCR::ABL1*^+^ preleukemic HSCs.**

**(A)** Hallmark pathways significantly upregulated in the HSC LMPP Early GMP cluster of *BCR::ABL1* p190 (top) and p210 (bottom) xenografts compared with control, in P-BM (left) and A-BM (right). Dot size indicates the number of genes, color indicates adjusted P value, and the x axis indicates the gene ratio. Pathways were identified by ORA analysis.

**(B)** Hallmark OXPHOS module score in the HSC LMPP Early GMP cluster of control, *BCR::ABL1* p190 and *BCR::ABL1* p210 xenografts from FL, CB, P-BM and A-BM.

**(C)** MitoTracker Green median fluorescence intensity (MFI) in CD34^+^ cells from FL HSPCs edited with *BCR::ABL1* p190 (top) or p210 (bottom) gRNAs, normalized to control-edited cells, 7 days after electroporation. Lines connect paired samples from the same fetal liver (n = 5 independent fetal liver samples). P values were calculated by paired t test.

**(D)** OXPHOS module score in HSC/LMPP/GMP, early lymphoid and ProB cells from each individual patient with Ph^+^ B-ALL in the Iacobucci et al. scRNA-seq dataset (related to Fig. 4D). Numbers below the plots indicate the number of cells analyzed.

**(E)** *BCR::ABL1* transcript levels in FL CD34^+^ HSPCs edited with *BCR::ABL1* p190 (left) or p210 (right) gRNAs, mixed 1:1 with control-edited cells and treated in vitro with vehicle or 500 μM metformin for 10 days, normalized to *HPRT1* and relative to vehicle-treated cells. Lines connect paired samples from the same fetal liver (n = 3-4). P values were calculated by paired t test.

**(F)** *BCR::ABL1*/*ABL1* transcript ratio in HSCs (CD34^+^CD38^−^CD19^−^CD10^−^) sorted from two patients with multilineage Ph^+^ B-ALL and treated in vitro with vehicle or the OXPHOS inhibitor IACS-010759 (100 nM) for 7 days, relative to vehicle-treated cells. Lines connect paired samples from the same patient.

**(G)** Human CD45^+^ engraftment, CD33^+^ myeloid output, CD19^+^ lymphoid output and GlyA^+^ erythroid output in FL control, *BCR::ABL1* p190 and *BCR::ABL1* p210 xenografts treated with untreated drinking water or metformin (5 mg/mL) for 6 weeks (from experimental design in Fig. 4F). Each dot represents one mouse; bars indicate mean ± s.d. P values were calculated by unpaired t test.

**(H)** Human CD45^+^ engraftment, CD34^+^CD10^+^CD19^high^ preleukemia, CD33^+^, CD19^+^ and GlyA^+^ output in A-BM BCR::ABL1 p210 xenografts treated with untreated water or metformin. Each dot represents one mouse; bars indicate mean ± s.d. P values were calculated by unpaired t test.

**Figure S10. Characterization of *IL7R*-mutant Ph-like preleukemia.**

**(A)** Frequency of CD71^+^ (erythroid), CD3^+^ (T), CD20^+^ (mature B), CD34^+^ (HSPC), CD34^+^CD19^+^ (lymphoid progenitor) and CD34^+^CD33^+^ (myeloid progenitor) cells in the bone marrow of control and *IL7R*^MUT^ FL xenografts, as a percentage of human CD45^+^ cells (CD3^+^, CD34^+^, CD34^+^CD19^+^, CD34^+^CD33^+^), CD45^-^ cells (CD71^+^) or CD19^+^ total B cells (CD20^+^). Each dot represents one mouse; horizontal lines indicate mean. P values were calculated by unpaired t test; only comparisons with P < 0.1 are labeled.

**(B)** Changes in cell-type abundance in *IL7R*^MUT^ xenografts relative to control in the scRNA-seq dataset, calculated with the scProportion test. The x axis shows the observed log2 fold difference (obs_log2FD); points in red indicate FDR < 0.05, and dashed lines indicate the log2 fold-change threshold of 0.58.

**(C)** Cell cycle phase distribution in the *IL7R*^MUT^ scRNA-seq dataset inferred by Seurat. Left, UMAP colored by inferred cell cycle phase (G1, S, G2/M). Right, proportion of cells in each phase for each cluster.

**(D)** Pseudotime analysis of the *IL7R*^MUT^ scRNA-seq dataset. UMAP with the inferred trajectory from slingshot with origin, internal, and endpoint nodes indicated.

**(E)** Distribution of cells from each cluster along pseudotime in the *IL7R*^MUT^ dataset; vertical lines indicate the median of each cluster. Pseudotime was inferred with HSC LMPP EarlyGMP as the root cluster, and no curve extension beyond terminal clusters (extend = “n”, stretch = 0)

**(F)** Clonal composition of ProB cells from the *IL7R*^MUT^ scRNA-seq dataset based on BCR sequencing. Each cell was assigned a clonotype using the CTstrict definition, which combines the V gene and CDR3 sequence of the heavy chain. Cells with a sequence string found in only one cell within a group were classified as singletons, and cells sharing an identical string with at least one other cell in the group were classified as part of an expanded clone.

**(G)** Immunoglobulin heavy chain (IGH) rearrangement status in ProB cells. Numbers next to each group indicate the number of cells with detectable IGH out of the total cells in the cluster. Bars show the percentage of IGH-detected cells with a complete V-D-J rearrangement or with J-only transcripts (no V, no D).

**(H)** IGHV family usage among rearranged IGH clonotypes in ProB VDJ 1 control and ProB VDJ 2 *IL7R*^MUT^ cells. Bars show the percentage of clonotypes using each IGHV family.

**(I)** Hallmark pathway enrichment in each cell cluster of *IL7R*^MUT^ xenografts compared with control. Top, pathways upregulated in *IL7R*^MUT^; bottom, pathways downregulated. Color indicates −log10(adjusted P value); * adjusted P < 0.05, ** < 0.01, *** < 0.001. Pathway enrichment was calculated by ORA analysis.

**(J)** OXPHOS module score in HSC/LMPP/GMP, early lymphoid and ProB cells from patients with *DUX4*-rearranged (n = 4 patients), Ph-like (n = 2 patients), and *ZNF384*-rearranged (n = 6 patients) B-ALL, each compared with the corresponding cells from normal donors. Numbers below the plots indicate the number of cells analyzed. P values were calculated with a linear mixed model of OXPHOS scores (score ∼ group + (1 | sample)), fitted by maximum likelihood with lme4, using emmeans contrasts, with Benjamini–Hochberg correction across the three states within each subtype; ns, not significant; ** P < 0.01, *** P < 0.001.

**(K)** Immunophenotyping of the bone marrow of *IL7R*^MUT^ xenografts treated with untreated drinking water or metformin (5 mg/mL) for 8 weeks (from experimental design in Fig. 5G), with control-edited xenografts shown as a reference (gray). Frequency of human CD45^+^ engraftment, CD19^+^, CD33^+^, CD71^+^, CD20^+^, CD3^+^, CD34^+^ and CD34^+^CD33^+^ cells. Each dot represents one mouse; bars indicate mean ± s.d. P values were calculated by unpaired t test; only comparisons with P < 0.1 are labelled.

