## Supplementary Figure 1 for "Human B-cell leukemia arises from a targetable preleukemic stem cell reservoir"

**A**

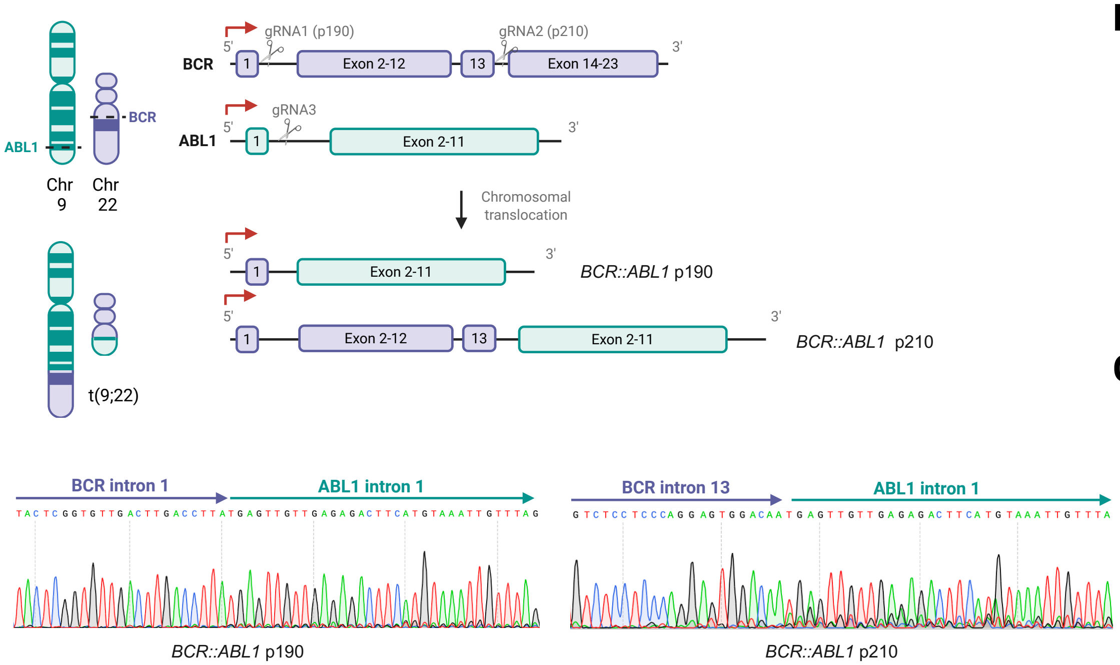


**B**

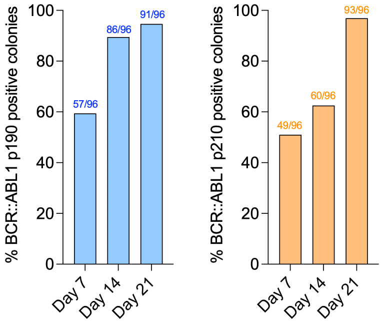


**C**

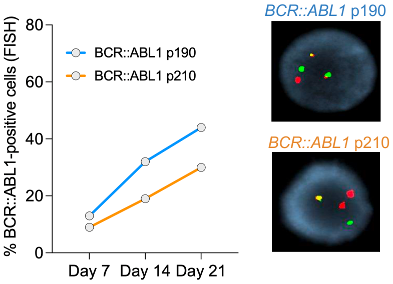


**D**

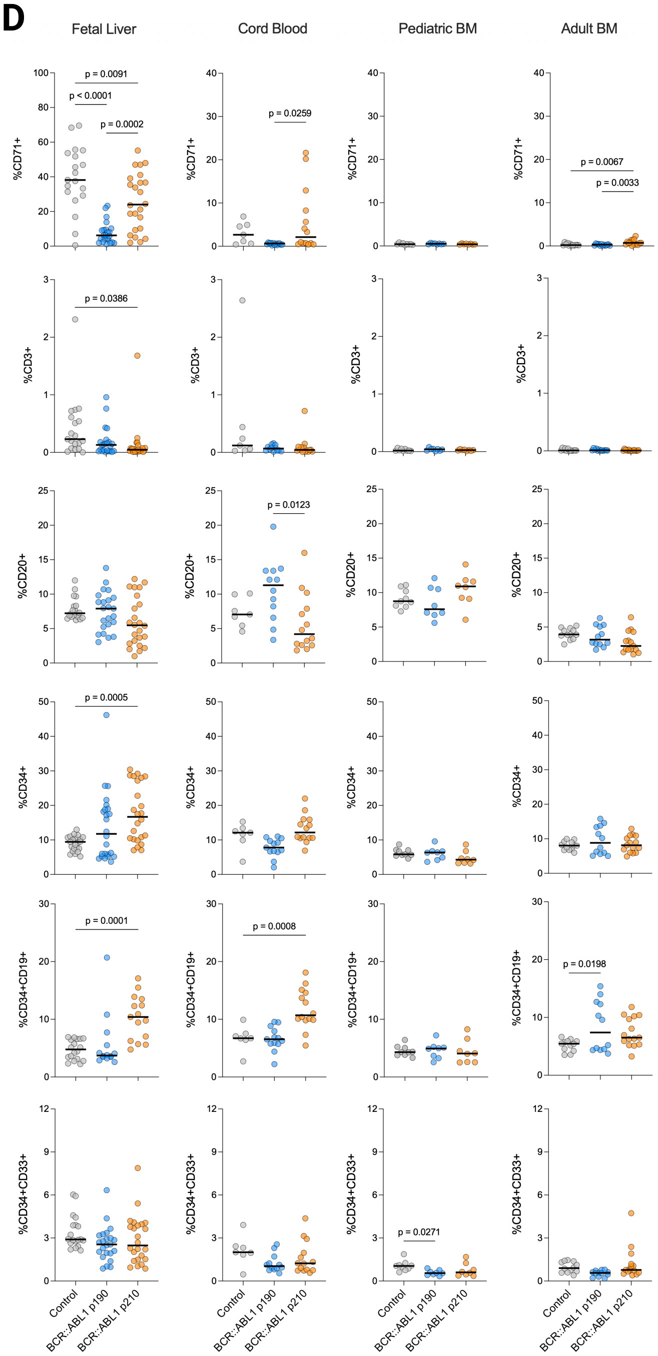


**E**

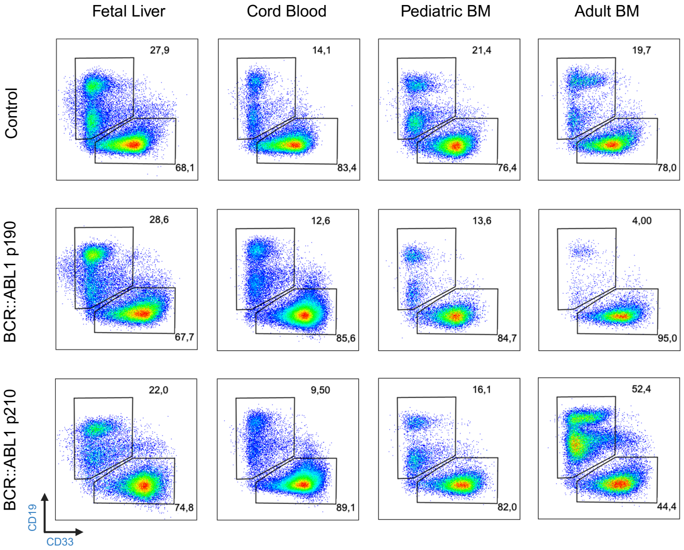


**F**

| FL | BCR::ABL1 p190 (% FISH-positive cells) | BCR::ABL1 p210 (% FISH-positive cells) |
| --- | --- | --- |
| CD19+ | 79.0% | 89.5% |
| CD33+ | 63.0% | 92.0% |

| A-BM | BCR::ABL1 p190 (% FISH-positive cells) | BCR::ABL1 p210 (% FISH-positive cells) |
| --- | --- | --- |
| CD19+ | 83.0% | 78.0% |
| CD33+ | 54.0% | 87.5% |
