## Supplementary Figure 2 for "Human B-cell leukemia arises from a targetable preleukemic stem cell reservoir"

**A**

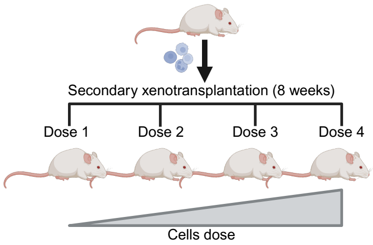



| Secondaries (FL) | Cell dose | 2nd transplantation engrafted/injected | Normal stem cell frequency | Pre-leukemia stem cell frequency |
| --- | --- | --- | --- | --- |
| Control | 16,000 | 0/5 | **1/497,039** [152,924-1,615,492] | |
| | 80,000 | 0/3 | | |
| | 400,000 | 2/3 | | |
| | 2,000,000 | 2/2 | | |
| *BCR::ABL1* p190 | 16,000 | 0/5 | | **1/1,776,489** [473,480-6,665,359] |
| | 80,000 | 0/3 | | |
| | 400,000 | 0/4 | | |
| | 2,000,000 | 2/2 | | |
| *BCR::ABL1* p210 | 16,000 | 0/4 | | **1/1,541,872** [403,847-5,886,805] |
| | 80,000 | 0/3 | | |
| | 400,000 | 0/3 | | |
| | 2,000,000 | 2/2 | | |

**B**

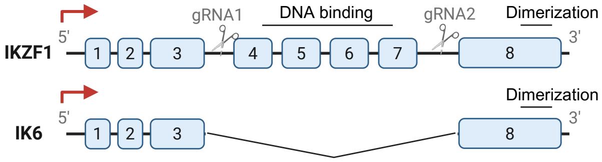



**C**

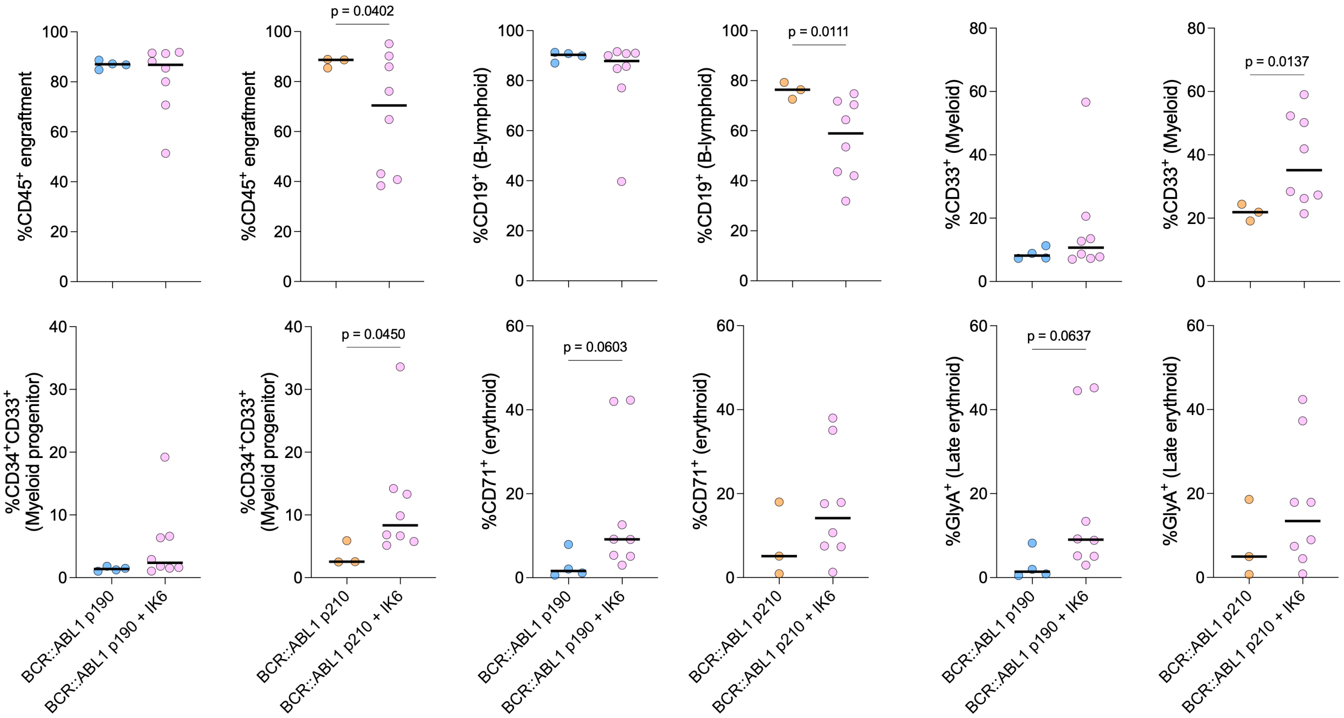



**D**

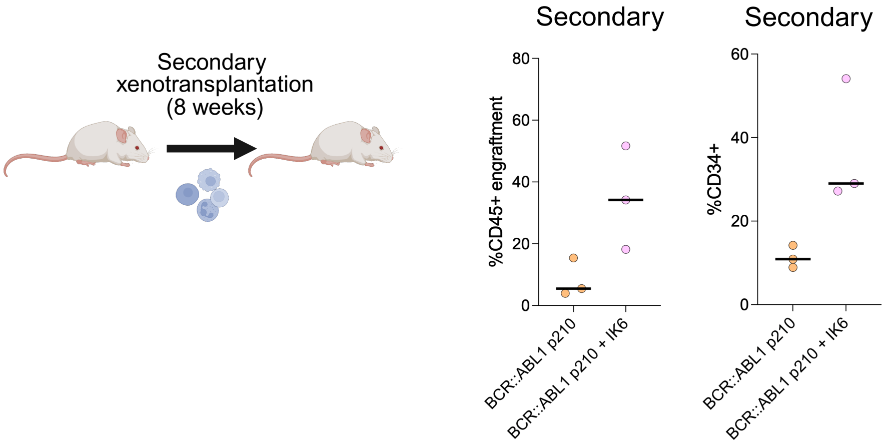
