## Supplementary Figure 3 for "Human B-cell leukemia arises from a targetable preleukemic stem cell reservoir"

**A**

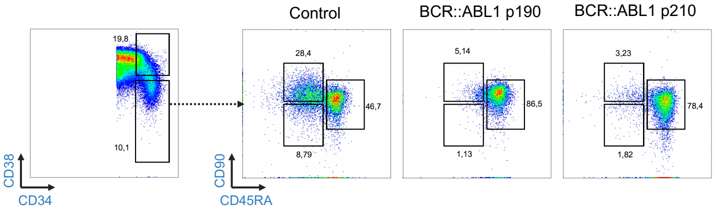


**B**

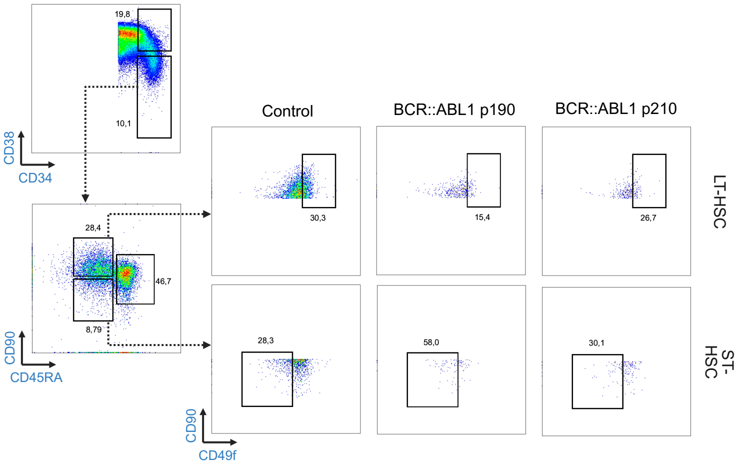


**C**

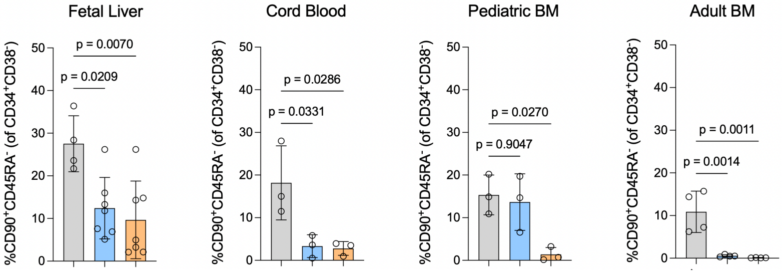


**D**

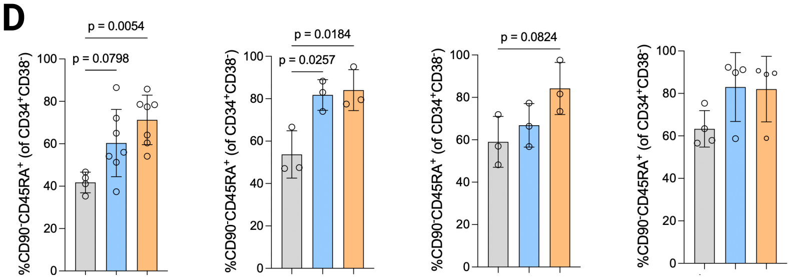


**E**

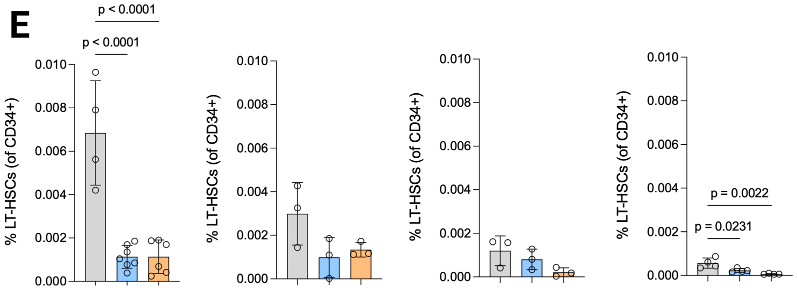


**F**

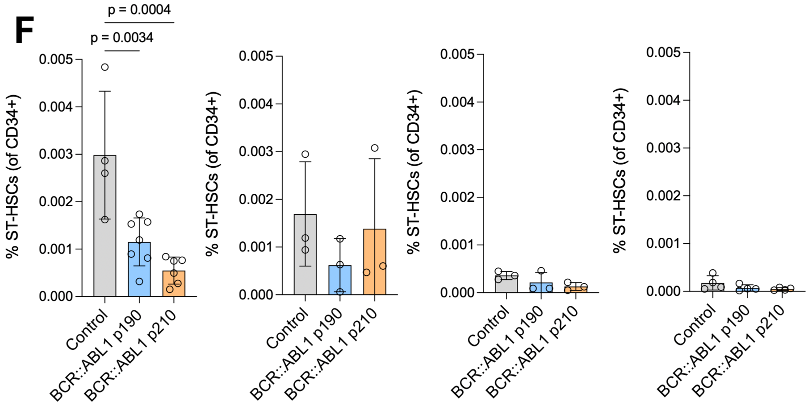


**G**

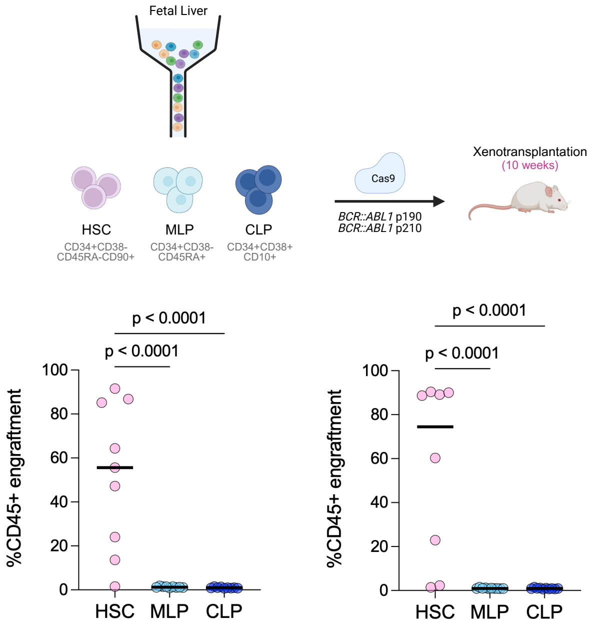


**H**

| Primaries FL BCR::ABL1 p190 | Cell dose | Transplantation engrafted/injected | Stem cell frequency |
| --- | --- | --- | --- |
| HSC | 2,500 | 2/3 | **1982** [626-6277] |
| | 7,500 | 3/3 | |
| | 22,500 | 3/3 | |
| MLP | 2,500 | 0/4 | > 22,500 |
| | 7,500 | 0/2 | |
| | 22,500 | 0/3 | |
| CLP | 2,500 | 0/3 | > 22,500 |
| | 7,500 | 0/3 | |
| | 22,500 | 0/3 | |

| Primaries FL BCR::ABL1 p210 | Cell dose | Transplantation engrafted/injected | Stem cell frequency |
| --- | --- | --- | --- |
| HSC | 2,500 | 2/3 | **1982** [626-6280] |
| | 7,500 | 3/3 | |
| | 22,500 | 2/2 | |
| MLP | 2,500 | 0/4 | > 22,500 |
| | 7,500 | 0/4 | |
| | 22,500 | 0/2 | |
| CLP | 2,500 | 0/4 | > 22,500 |
| | 7,500 | 0/3 | |
| | 22,500 | 0/3 | |
