## Supplementary Figure 4 for "Human B-cell leukemia arises from a targetable preleukemic stem cell reservoir"

**A**

| scRNA-seq | Fetal Liver | Cord Blood | Pediatric BM | Adult BM |
|---|---|---|---|---|
| Control | 23491 cells | 11691 cells | 18529 cells | 13862 cells |
| *BCR::ABL1* p190 | 25237 cells | 16419 cells | 16891 cells | 12463 cells |
| *BCR::ABL1* p210 | 21319 cells | 17184 cells | 14325 cells | 15510 cells |

| scATAC-seq | Fetal Liver | Adult BM |
|---|---|---|
| Control | 9878 cells | 7676 cells |
| *BCR::ABL1* p190 | 8359 cells | 9022 cells |
| *BCR::ABL1* p210 | 11342 cells | 7132 cells |

**B**

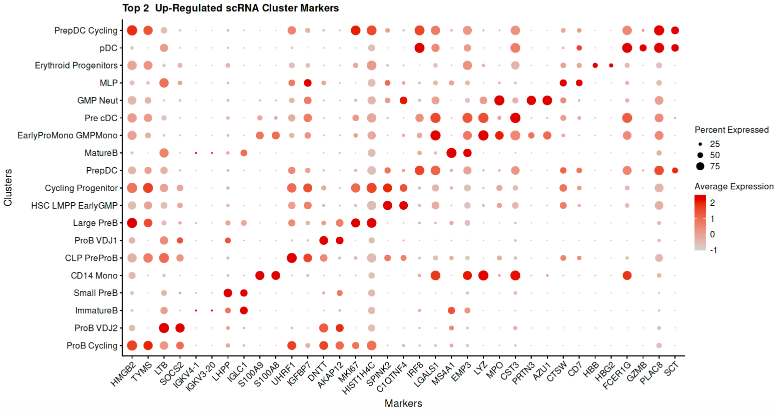


**C**

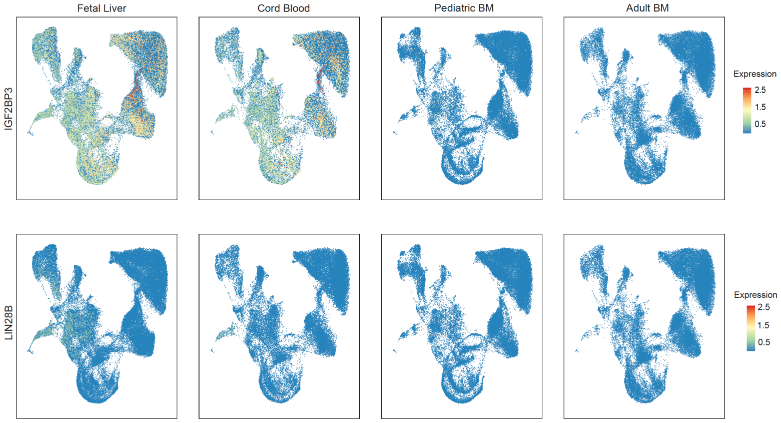


**D**

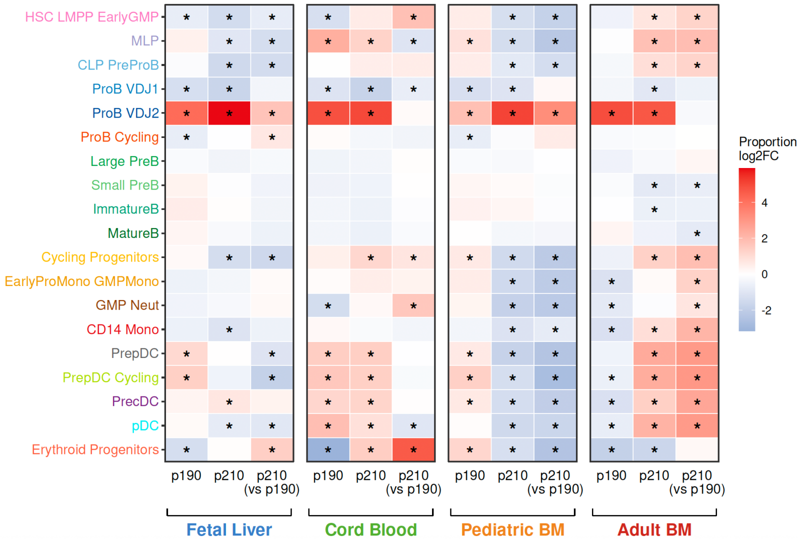
