## Supplementary figures and images for "Human B-cell leukemia arises from a targetable preleukemic stem cell reservoir"

### Supplementary Figure 5

#### SUPPLEMENTARY FIGURE 5

**A**

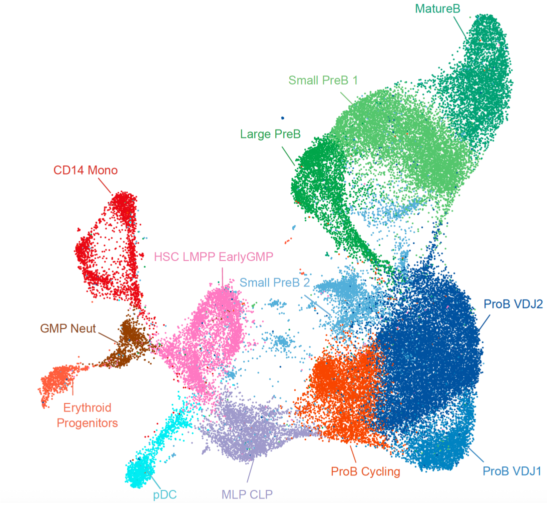


**B**

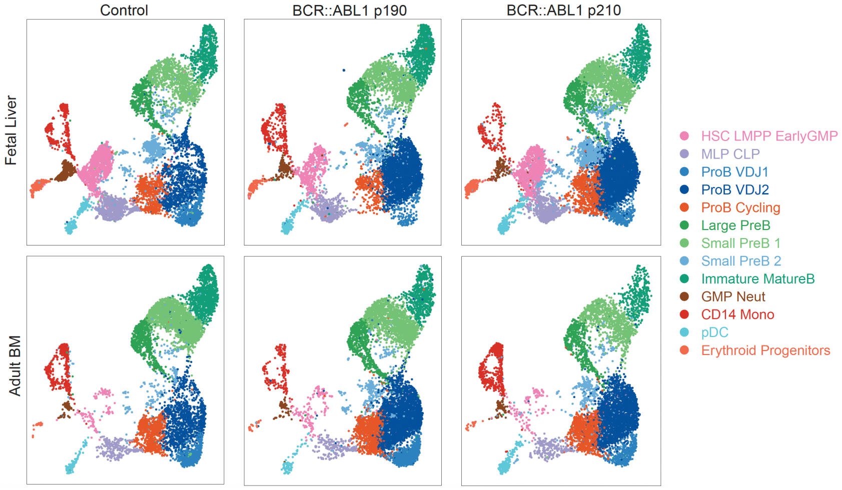


**C**

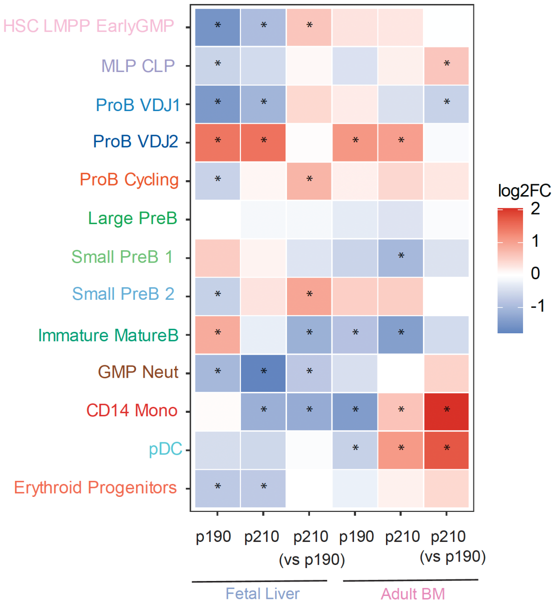


**D**

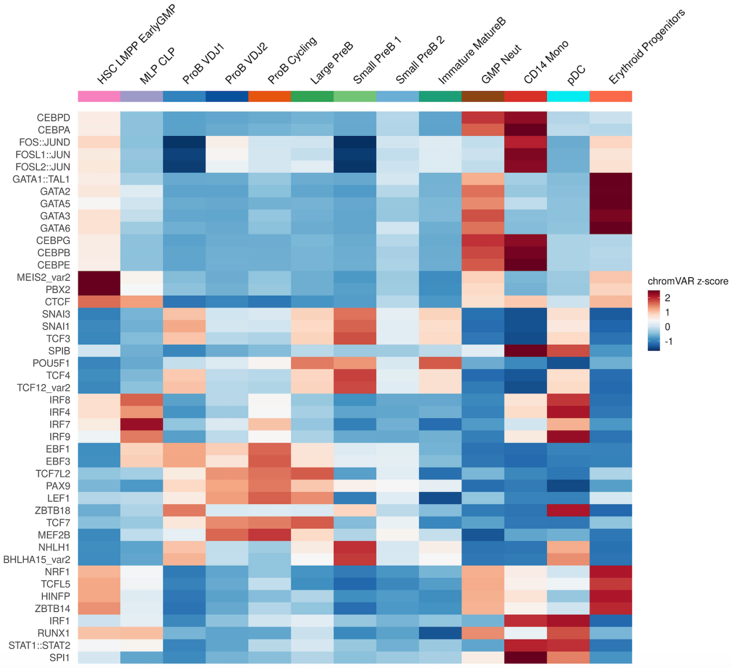


**E**

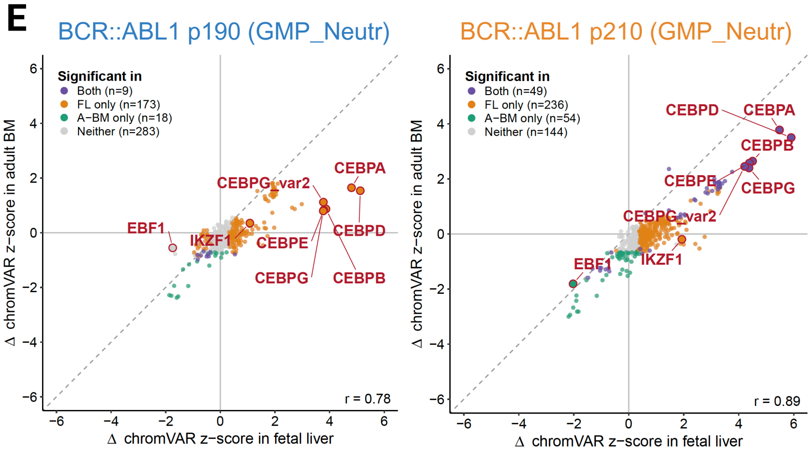


**F**

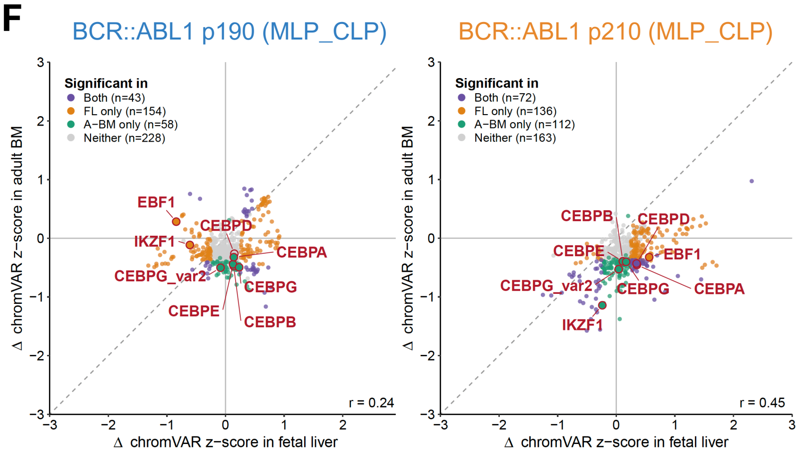

### Supplementary Figure 6

#### SUPPLEMENTARY FIGURE 6

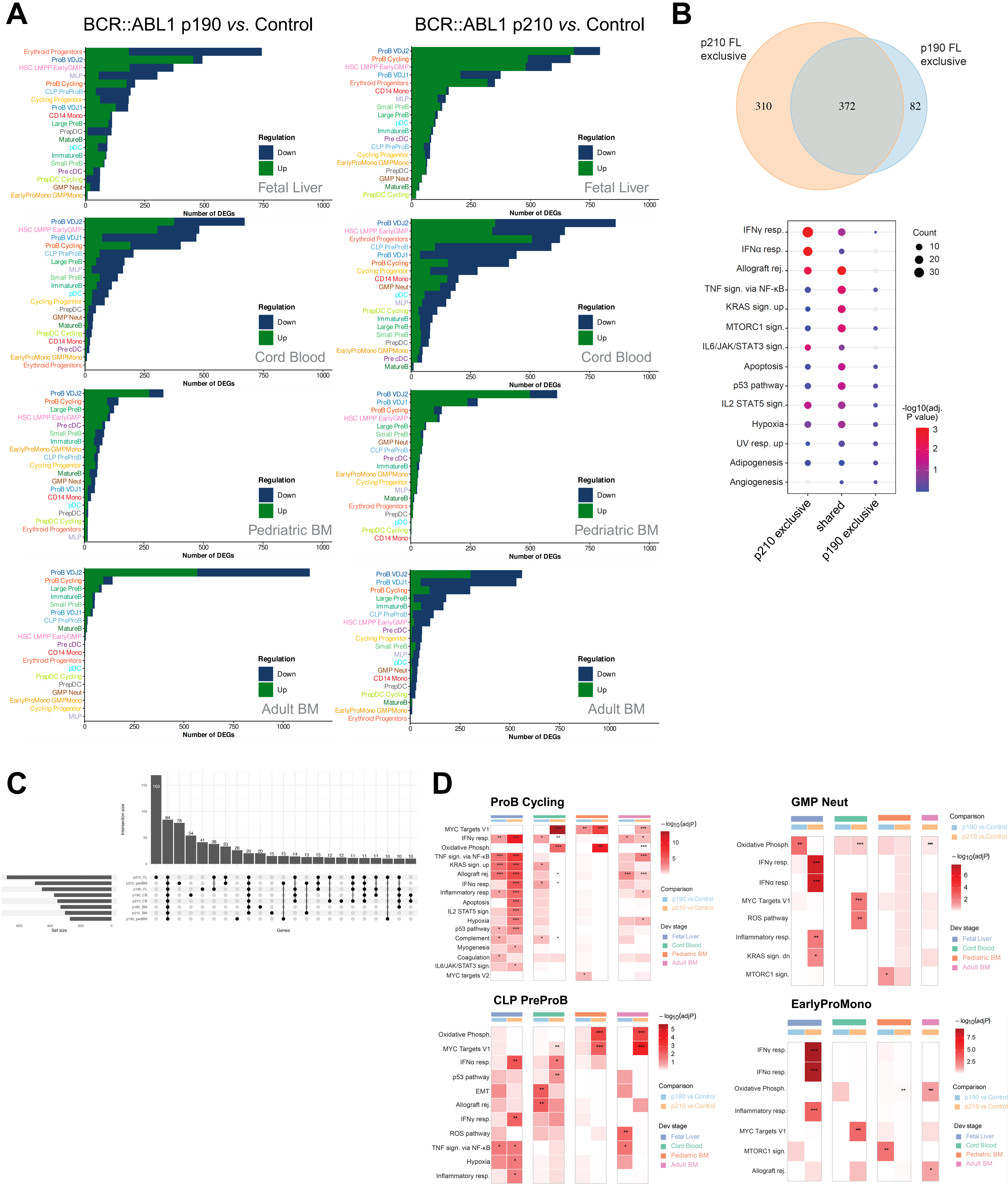

### Supplementary Figure 7

#### SUPPLEMENTARY FIGURE 7

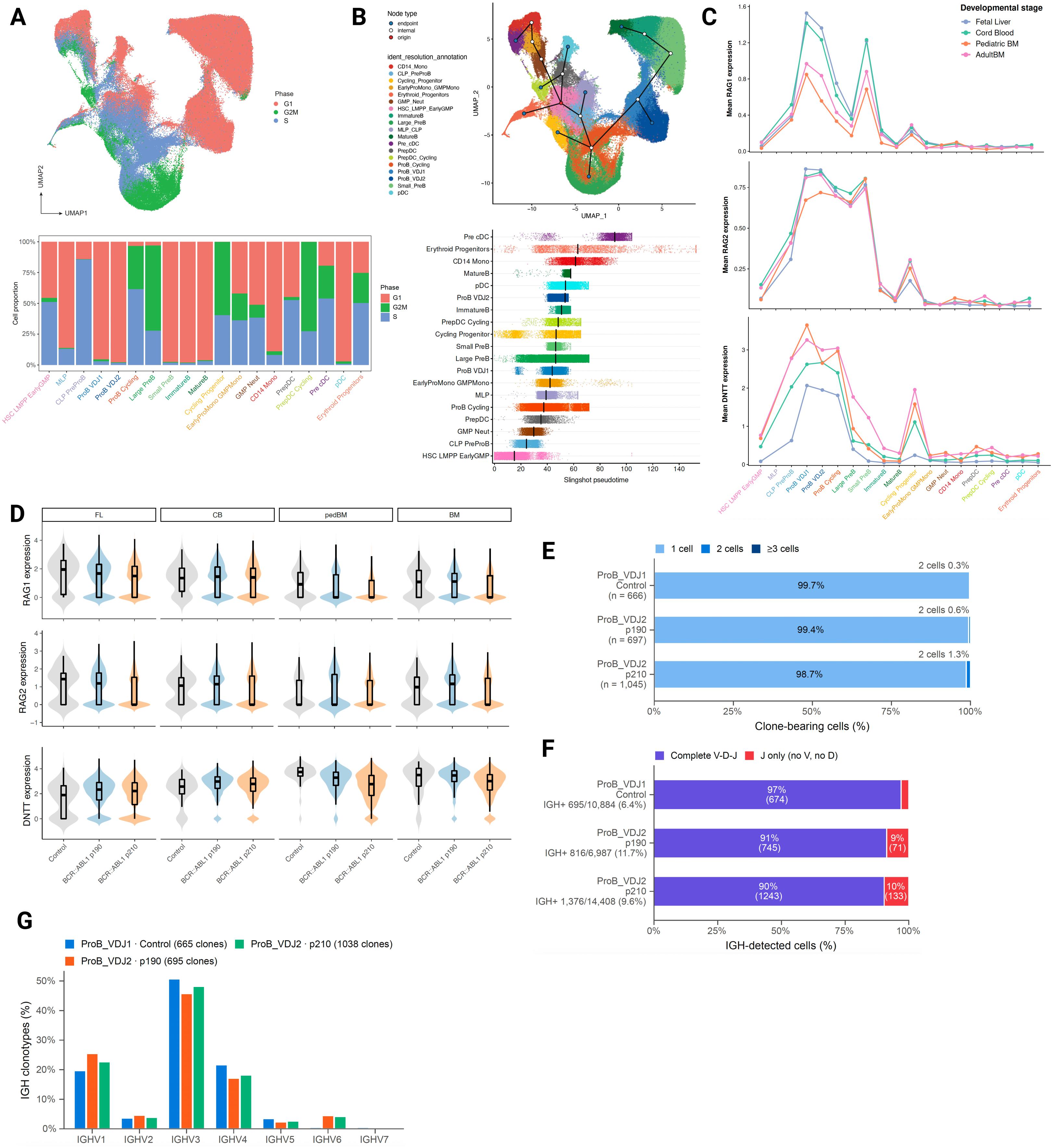

### Supplementary Figure 8

#### SUPPLEMENTARY FIGURE 8

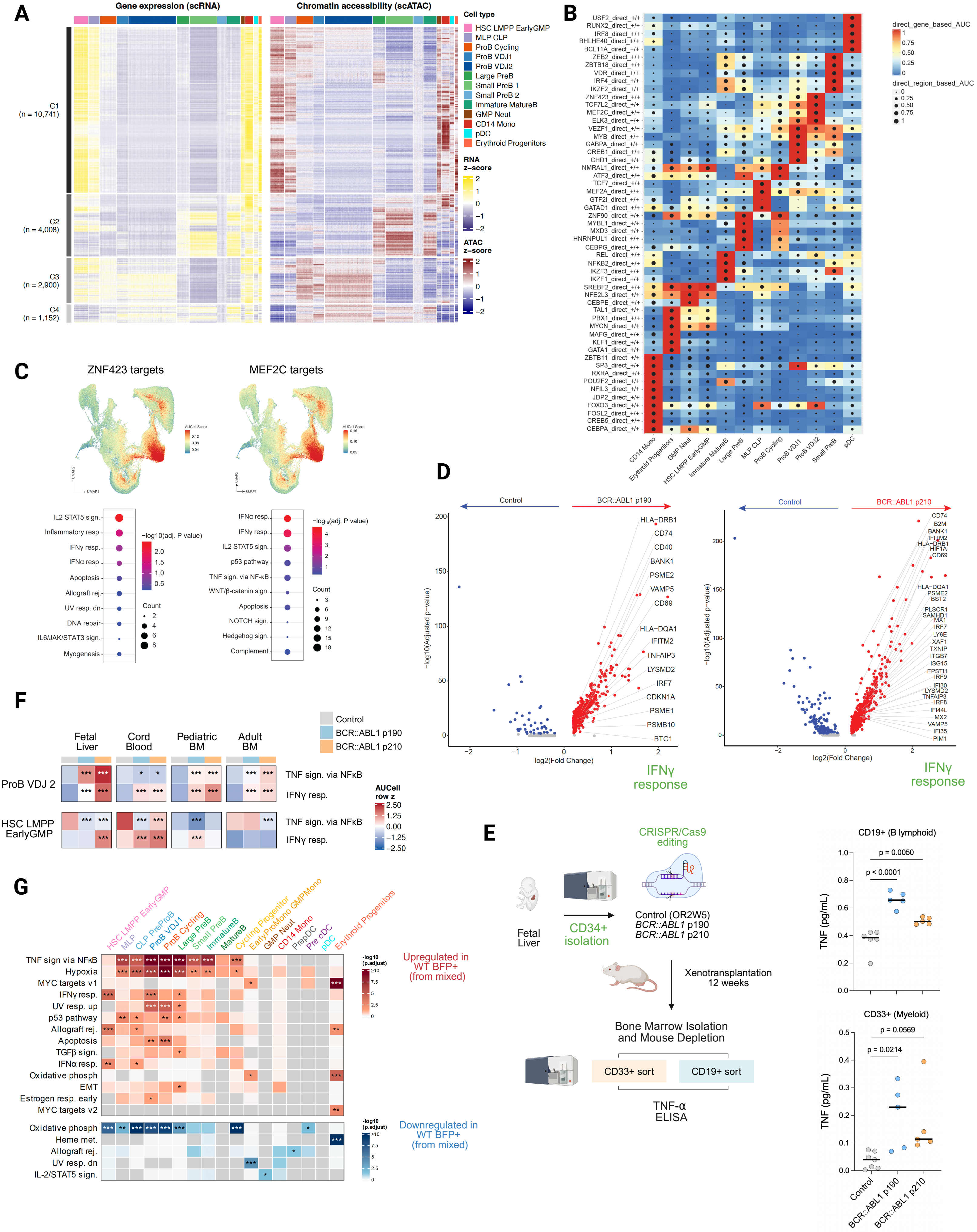

### Supplementary Figure 9

#### SUPPLEMENTARY FIGURE 9

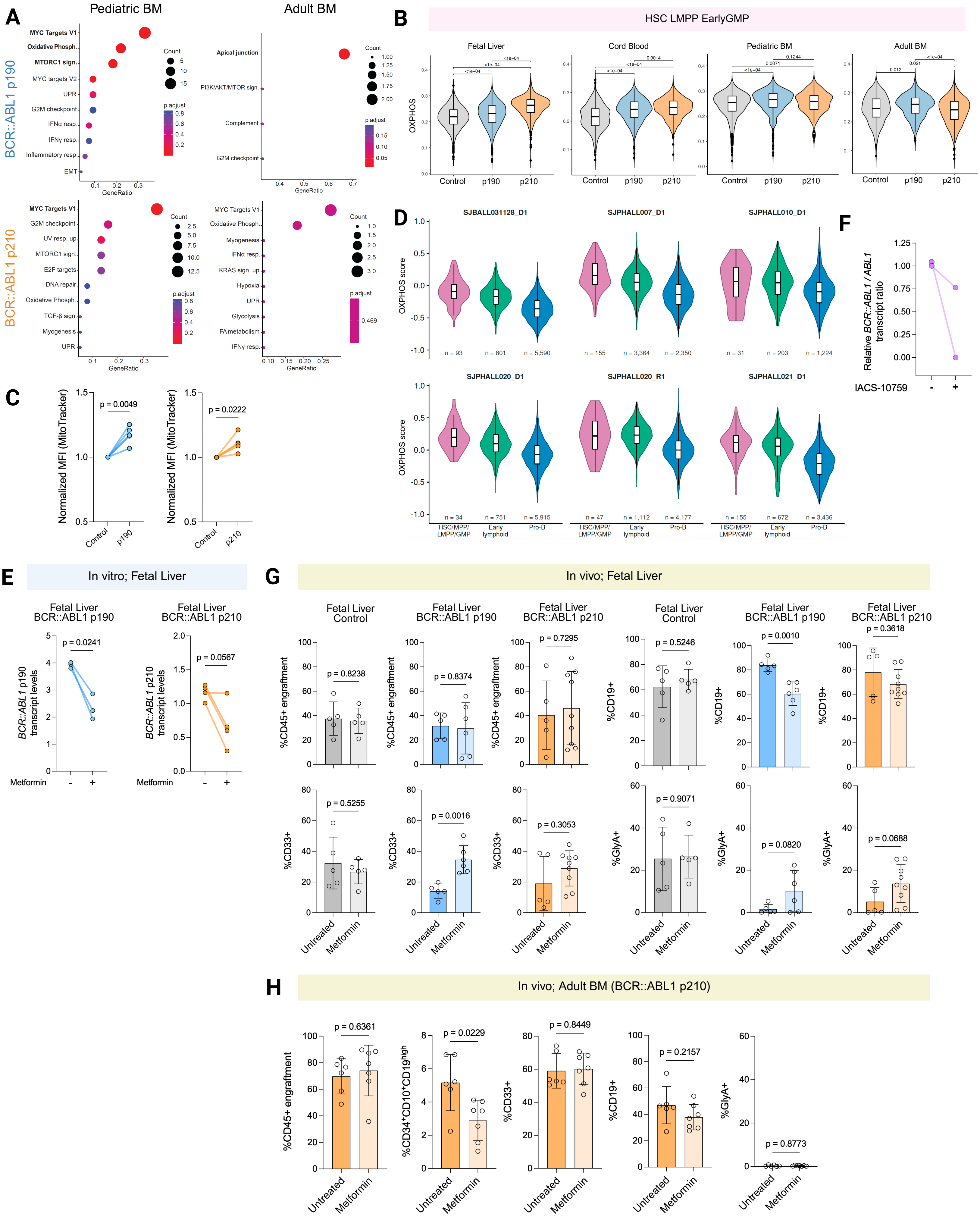

### Supplementary Figure 10

#### SUPPLEMENTARY FIGURE 10

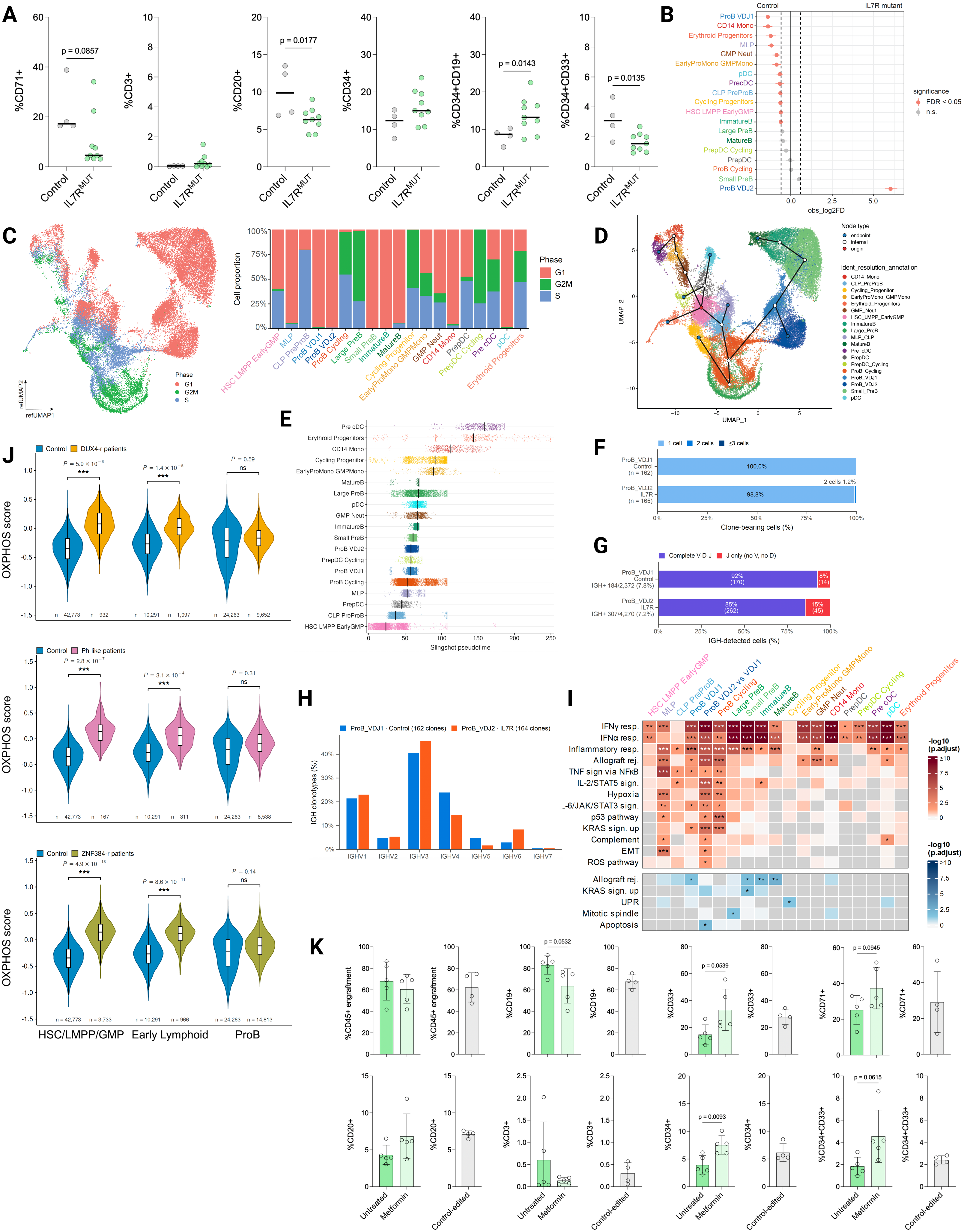
